# Evaluating machine-learning-guided directed evolution under practical screening budgets

**DOI:** 10.64898/2026.12.28.777132

**Authors:** Elisabet Manaskova, Anton Bushuiev, Jiri Damborsky, Jiri Sedlar, Josef Sivic

## Abstract

Machine-learning-guided directed evolution improves proteins over successive rounds of experimental screening, yet functional assays such as catalytic activity often test only tens of variants per round. Established benchmarks such as ProteinGym evaluate how well models order an entire mutational landscape rather than how reliably they recover top variants under practical screening budgets. To address this gap, we introduce **EvolveGym**, a benchmark of published deep mutational scanning data scoring top-variant recovery across nomination sizes from 4 to 96 variants over three practical tasks: identifying beneficial single-point mutations (487 assays, including 96 functional assays), assembling higher-order multi-mutants (44 landscapes), and searching combinatorially complete site-saturated libraries (15 landscapes). Using EvolveGym, we also introduce **EvolveRank**, a lightweight active-learning method that avoids regressing noisy, condition-dependent assay values by training a pairwise preference classifier on measured variant pairs and aggregating Swiss-system tournament comparisons into a global ranking. Benchmarking 17 methods at an 80-measurement budget (16 nominations), EvolveRank places 77.5% of its single-mutant nominations in the true top 5%, outperforming the Gaussian-process model Kermut under both random sampling (40.8%) and active selection (68.6%), and improving precision by nine percentage points over regression at a matched representation. Across tasks and nomination sizes, however, no single method dominates. On multi-mutant landscapes, additive and Gaussian-process models lead when mutational effects combine nearly additively, whereas EvolveRank leads under strong epistasis. Combining Kermut and EvolveRank in a simple rank-based ensemble matches the stronger method in both regimes without prior knowledge of how mutations interact.

## 1 Introduction

Protein engineering aims to improve a measurable property, such as catalytic activity, binding affinity, or stability, by mutating a protein’s sequence. The number of candidate variants grows exponentially with sequence length and mutational depth (number of mutations), so only a vanishing fraction can ever be measured. Directed evolution proceeds by iteration: each round screens a small library and carries the best variants forward into the next round of mutagenesis [1, 2].

Machine learning promises to cut experimental costs by predicting which variants are worth constructing and measuring [3]. Existing approaches fall into two main families. Zero-shot methods score variants from large-scale unlabeled sequence data alone; protein language models, whose sequence likelihoods correlate with fitness, are the leading example [4, 5]. Supervised methods instead learn from measurements of the target protein itself, either from a fixed set of labeled variants or by choosing which variants to measure next (active learning). Such target-specific supervision is often required because evolutionary likelihood is an imperfect proxy for engineering utility: it reflects natural selection rather than the property being optimized [6], and is further confounded by pretraining sampling, homology, and scaling biases [7–9].

Each round of directed evolution faces the same practical question: which small batch of candidate variants should be constructed and tested next. Yet established benchmarks do not evaluate how well methods recover top variants within such a screening budget, and most supervised predictors are trained to regress raw assay values rather than to rank candidates relative to one another. We address both limitations while keeping the benchmark evaluation criterion independent of how individual models are trained.

First, on the evaluation side, large-scale benchmarks primarily score how well a model orders an entire mutational landscape [10], so a method can rank well overall yet place the true best variants just below the screening cutoff, where they are never tested. Moreover, their supervised tracks train on far more labels than a campaign typically collects. Studies that do evaluate under campaign-like budgets each use their own handful of landscapes or omit one or more directed-evolution regimes, leaving single-mutant discovery, higher-order multi-mutant assembly, and exhaustive site-saturation uncompared under a shared protocol [11–15]. As a result, a practitioner cannot tell from the literature which method to use across campaign stages.

Second, on the modeling side, although probabilistic regression is well motivated in Bayesian optimization when uncertainty guides exploration, most low-budget predictors fit a regressor to raw measured values and greedily select the top-scoring variants. Yet quantitative assay readouts often vary across experimental days, plates, or laboratories, while inactive variants cluster near the assay floor and strong variants approach readout saturation [16–18]. Such distortions are especially pronounced for functional readouts measured on arbitrary scales, whereas the relative ordering of variants remains far more stable. Learning to rank variants directly from pairwise comparisons therefore better aligns the training objective with variant selection, as we confirm on functional assays in Section 5.

### Contributions

This work makes three contributions. First, we introduce **EvolveGym**, a method-agnostic benchmark of measured deep mutational scanning (DMS) data that evaluates top-variant recovery under configurable screening budgets (from 4 to 96 nominated variants across 80- and 480-measurement campaigns) over three tasks drawn from practice (Figure 1; Section 3): finding beneficial single-point mutations (Ladder A; 487 assays, including 96 functional assays), assembling higher-order multi-mutants from measured singles and doubles (Ladder B; 44 landscapes), and searching combinatorially complete site-saturated libraries (Lattice; 15 landscapes). Second, we present **EvolveRank**, a lightweight active-learning method tailored to small screening budgets (16–80 variants) that requires no language-model fine-tuning (Section 4). Using frozen protein language model embeddings, EvolveRank trains a pairwise preference classifier on all pairs of measured variants and aggregates Swiss-system tournament predictions into a global ranking via a Bradley–Terry model. Third, we benchmark 17 methods across EvolveGym (Section 5). On single-mutant discovery at an 80-measurement budget (16 nominations), active round-by-round selection raises top-5% precision from 46.6% under random sampling to 77.1% (SaProt-650M), and pairwise ranking improves precision from 62.5% to 71.6% over the regression baseline EVOLVEpro at a matched ESM-2 15B representation. With SaProt-1.3B embeddings, EvolveRank reaches 77.5% top-5% precision and recovers the single best variant in 37.0% of assays, compared with 68.6% and 27.9% for the active-learning Gaussian-process model Kermut. Across tasks and nomination sizes, however, no single method dominates: Gaussian-process and additive models lead on abundance assays, 96-variant shortlists on 480-measurement Lattice, and nearly additive multi-mutant landscapes, whereas EvolveRank leads on multi-mutant landscapes with strong epistasis. Combining Kermut and EvolveRank in a simple rank-based ensemble matches the stronger specialist across both multi-mutant regimes without prior knowledge of how mutations interact.

**Fig. 1.**
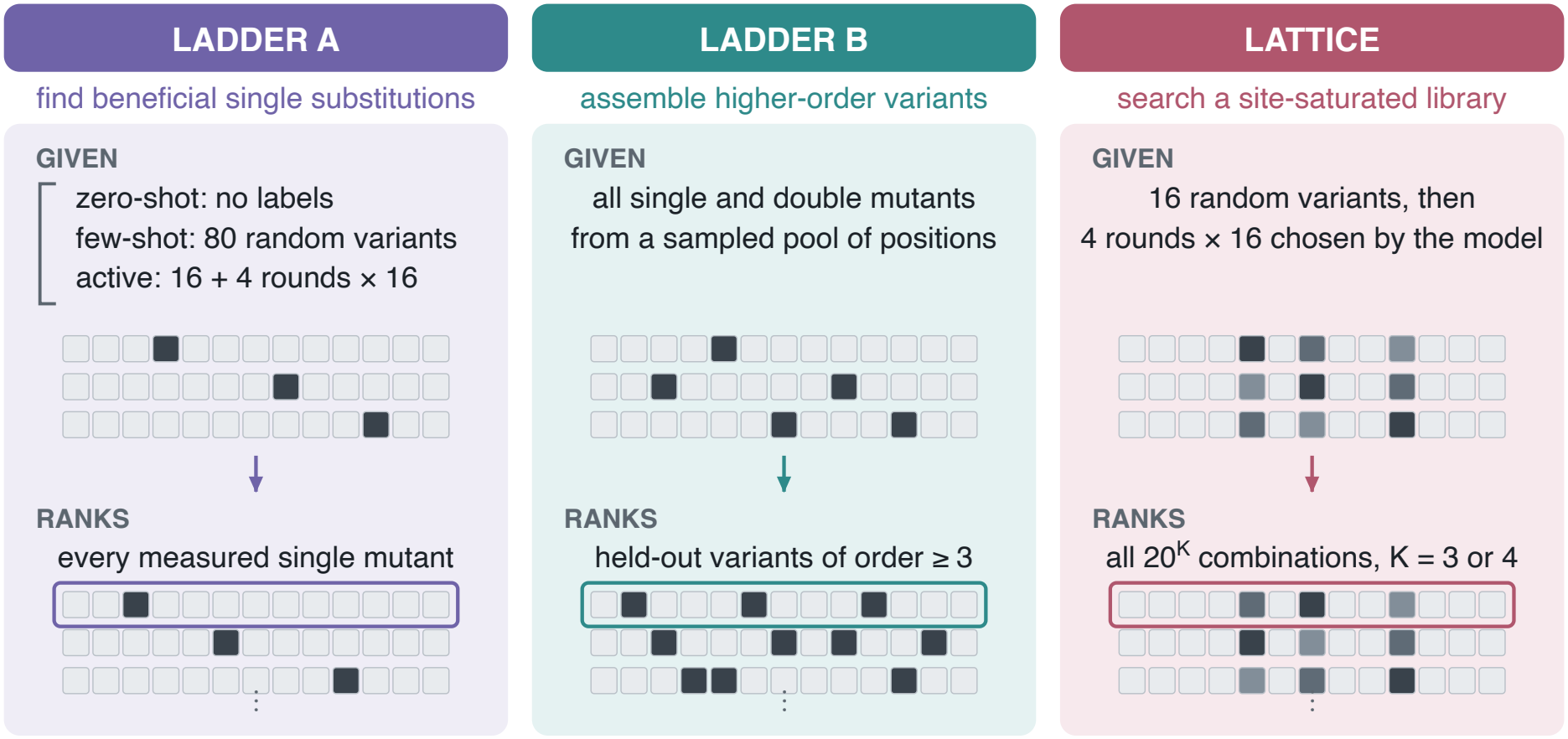
The three tasks of EvolveGym. Each row of squares is one variant of the optimized protein, with dark squares marking mutated positions; in Lattice the mutations fall at the same positions in every variant, the shade standing for a different amino acid. Every column states what a method is *given* and what it must *rank*. In every task the method ranks all candidate variants and is scored on the 16 it nominates (top row boxed; primary batch size *b*=16 and nomination size *k*=16 illustrated), using the metrics of Table 1. Ladder A compares three regimes at a matched budget of 80 measured variants, Ladder B receives a sampled pool of single and double mutants up front with no acquisition, and Lattice runs a closed loop over a combinatorially complete library.

**Table 1.**
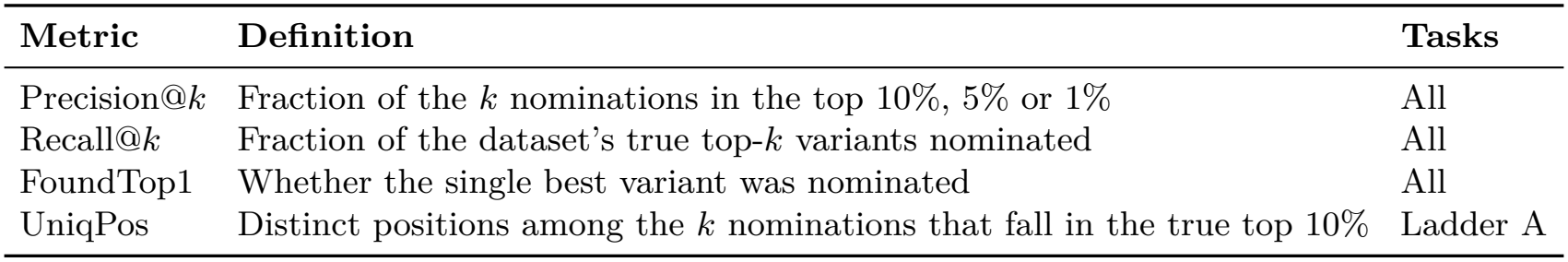
Metrics. Higher is better for all four. Each is computed on the *k* variants a method nominates (*k* = 16 in our primary comparison across all 17 methods, and *k* ∈ {4, 8, 16, 32, 64, 96} across the multi-budget suite in Section 5.4 and Appendix E.4), then averaged across datasets with 95% bootstrap confidence intervals over 1,000 resamples. Precision@*k* is measured against percentile bands of the landscape, whereas Recall@*k* is measured against the dataset’s own *k* best variants.

## 2 Related Work

### Benchmarks

The most widely used benchmark for protein fitness prediction is ProteinGym [10], which aggregates 217 substitution DMS assays into a zero-shot and a supervised track. ProteinGym’s evaluation metrics include Spearman correlation, NDCG (normalized discounted cumulative gain), AUC (area under the receiver operating characteristic curve), MCC (Matthews correlation coefficient) and top-decile recall, which rewards recovering hundreds to thousands of variants, far more than a campaign can build; its supervised track also trains on roughly 80% of each assay under five-fold cross-validation. FLIP and FLIP2 [19, 20], TAPE [21], PEER [22] and CombinGym [23] likewise report whole-set rank correlation. FLIP, FLIP2, and CombinGym additionally evaluate generalization from lower-order to higher-order mutants, FLIP2 and CombinGym report NDCG to emphasize high-fitness variants near the top of the ranking, and PLMFit [24] benchmarks fine-tuning of protein language models across supervised splits. FLEXS [25] evaluates closed-loop exploration under budget and round constraints, but almost all of its landscapes are *in-silico* oracles rather than wet-lab measurements. Conversely, Li et al. [11] adopt a campaign-style budget-limited metric on real measurements, but only over 16 predominantly TrpB curated libraries, all 3- or 4-site site-saturated combinatorial landscapes, so they never test identification of beneficial single-point mutations or the assembly of multi-mutants across a protein. In concurrent work, Ding et al. [15] evaluate budget-matched variant selection across the 217 ProteinGym assays (spanning 20–500 measurements, including 96-variant screens and active learning on a 27-assay subset), comparing existing zero-shot scorers and regression-based active learners; however, they do not evaluate pairwise ranking methods or separate single-mutant discovery from higher-order multi-mutant assembly and exhaustive site-saturation libraries. In contrast, EvolveGym combines wet-lab measurements, all three mutational regimes, and budget-limited top-variant metrics under explicit measurement and acquisition constraints (Appendix A; table A.1).

### Selecting variants to measure

Methods differ mainly in which part of sequence space they search. *Scan-and-combine* approaches first rank single-point mutations—using experimental measurements, zero-shot models, or both—and recombine the top-ranked hits. Examples range from greedy hit accumulation [26] and language-model-guided antibody maturation [5] to EVOLVEpro, which iteratively fits a regression head on language-model embeddings of the measured variants [6], and FolDE, which warm-starts low-*N* active learning with zero-shot likelihoods [13]. MULTI-evolve extends this paradigm by measuring pairwise combinations of beneficial single mutations to extrapolate to higher orders [27], although a subsequent reanalysis found that an additive model matches MULTI-evolve’s multi-mutant predictions almost perfectly [28]. *Site-saturation* approaches instead fix a few targeted positions (often near the active site) and search amino-acid combinations there, either iteratively [29] or simultaneously. In this setting, MLDE trains a regression model on a measured subset to score the remaining library [30], refined by zero-shot-guided sampling [31], library co-optimization [32], and multi-round active learning [12]. Across both search strategies, most methods fit a regression model to measured property values. Paired with a probabilistic model such as a Gaussian process [12, 33], regression supports Bayesian optimization, where predictive uncertainty enables acquisition rules such as upper confidence bound (GP-UCB) to balance exploiting high predictions against exploring uncertain variants; deterministic regressors instead select top predictions greedily. We systematically compare zero-shot, regression-based, and ranking-based selection across both scan-and-combine and site-saturation tasks under matched budgets.

### Ranking objectives

Several recent methods replace or supplement value regression with ranking losses in protein fitness prediction. FSFP [34] and Lee et al. [35] fine-tune protein language models with learning-to-rank objectives, RankReg combines ranking and regression losses to predict variant scores [36], and ESMRank trains a cross-protein gradient-boosted ranker on frozen language-model and sequence features across public DMS assays for zero-shot missense scoring [37] (while PRIMO pretrains a cross-assay transformer for few-shot in-context prediction [38]). All of these approaches predict a single scalar score per variant and select the highest-scoring candidates. In contrast, EvolveRank jointly compares pairs of candidate embeddings with a lightweight preference classifier trained only on the target assay’s measurements and aggregates tournament outcomes into a global ranking.

Closest in spirit are preference-alignment methods adapted to directed evolution by Ibarraran et al. [14], based on ERA [39] and DPO [40], which post-train a generative language model on pairwise preferences among measured variants—ERA incorporating the magnitude of measured fitness differences, and DPO using only which variant is better. However, whereas EvolveRank fits a lightweight tree ensemble on frozen representations without gradient updates, these adaptations fine-tune a 1.4B-parameter protein language model and were evaluated at much larger combinatorial-library budgets (96 measurements per round and 384 training variants in total); we test how well they transfer to small screening budgets in Section 5.

### Rank aggregation from pairwise comparisons

Recovering a global ordering from noisy pairwise comparisons is a classical problem, spanning the Bradley–Terry model [41] and its Plackett–Luce generalization, spectral estimators such as Rank Centrality [42], and active comparison schedules that focus budget on identifying the top-*k* items rather than ordering the entire pool [43]. Building on this literature, EvolveRank avoids evaluating all 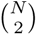 candidate pairs at inference time by running a logarithmic number of Swiss-system tournament passes to concentrate comparisons among top contenders before fitting a global Bradley–Terry ranking.

### Landscape structure

Finally, how hard a mutational landscape is to search depends on epistasis—non-additive interactions in which the effect of a mutation depends on which other mutations are present in the protein [44]. GraphFLA [45] characterizes measured fitness landscapes by topographical statistics, including the fraction of reciprocal-sign epistatic motifs, where two mutations reverse the sign of each other’s effect. We use this measure to stratify our multi-mutant landscapes and explain when additive or Gaussian-process models versus pairwise ranking prevail.

## 3 EvolveGym: Benchmark for ML-guided directed evolution

No experimental assay offers both broad positional coverage and complete measurement of the combinations those positions allow, so EvolveGym spans the trade-off with three tasks (Figure 1). Ladder A asks which single-point mutations are worth making, Ladder B how to combine them, and Lattice how to search a few positions exhaustively. All three are scored on the same question: how many of the best variants a method nominates within a fixed budget, supporting nomination sizes from low-throughput screens (*k* ∈ {4, 8, 16} at 80 measurements) up to 96-well plate campaigns (*k* ∈ {8, 16, 32, 64, 96} at 480 measurements; Section 5.4 and Appendix E.4).

### 3.1 Tasks and evaluation protocols

#### Ladder A: beneficial single-point mutations

The first task is the one that opens a campaign: deciding which single-point mutations to measure. A method ranks every single-point variant measured in the assay and nominates its top *k* candidates (*k* = 16 in our primary evaluation). We compare three regimes: zero-shot methods use no labels; supervised few-shot methods are trained on a random sample of 80 variants (or on its first 16 variants for the *n* = 16 baselines); and active learning begins from those same 16 initial variants and acquires a further 64 over four rounds of 16 (80 measurements in total, or 96 + 4 × 96 = 480 in the 96-well plate setting). A method may nominate variants it has already measured, so that an active learner is credited for a top variant it finds in an early round. Zero-shot scoring is deterministic; the other two regimes are averaged over 10 independent simulations per dataset. Ladder A is evaluated on 487 deep mutational scanning assays.

#### Ladder B: assembling higher-order variants

The second task is the step that follows: given measurements of single and double mutants, decide which higher-order combinations are worth building. In each split, we sample a pool of single-point mutations and train each method on all measured single and double mutants formed from that pool (median 88 training variants per split; Appendix B). The method must then rank all held-out variants carrying three or more mutations from the pool and nominate its top *k* (*k* = 16 in our primary evaluation). Unlike the other two tasks, Ladder B has no measurement rounds: every method sees the same training data and never chooses what to measure next, so it tests generalization from single and double mutants to higher-order combinations alone. Each landscape is split 10 times independently, with pools grown until they cover at least 100 held-out variants of order three or more. Ladder B is evaluated on 44 multi-mutant landscapes.

#### Lattice: searching a site-saturated library

The third task is the site-saturation campaign: a few positions are chosen in advance and every amino-acid combination at them has been measured, so a method can be run as a closed loop rather than on a fixed split. In our primary setting, a campaign starts from 16 variants drawn uniformly at random and runs for four rounds, each revealing the true fitness of the method’s top 16 not-yet-measured predictions, for 80 measurements in total (96 + 4 × 96 = 480 in the 96-well plate setting); each campaign is repeated 10 times. For methods that rank the candidate pool, final top-*k* nominations are selected from the full pool, including previously measured variants. The acquisition budget includes the initial measurements; scoring the final nominations does not provide additional measurements to the model. Measured fitness is available for at least 93% of each landscape; proposals without recorded fitness are handled as described in Appendix B.4. Lattice is evaluated on 15 combinatorially complete landscapes, 12 over three positions (20^3^ = 8,000 variants) and three over four (20^4^ = 160,000).

### 3.2 Metrics

Every method produces the same output—a ranked list of candidates from which the top *k* are nominated— so the evaluation criterion is agnostic to whether a model was trained by zero-shot likelihood, value regression, Bayesian optimization, or pairwise ranking. In Section 5 (Tables 2–4) we use *k* = 16 (at an 80-measurement budget for Ladder A and Lattice) as our primary low-throughput reference point because it reflects one small screening batch while avoiding single-pick variance; Section 5.4 and Appendix E.4 evaluate *k* ∈ {4, 8, 16} at 80 measurements and *k* ∈ {8, 16, 32, 64, 96} at 480 measurements (96-well plate campaigns). Table 1 defines the four metrics. Together they ask three different questions of the *k* nominations: how many are exceptional (Precision@*k*, FoundTop1), how much of the true peak was captured (Recall@*k*), and whether the hits are spread across enough positions to be recombined into multi-mutants (UniqPos)—because a set of hits concentrated at one position, however strong, cannot be combined.

**Table 2.**
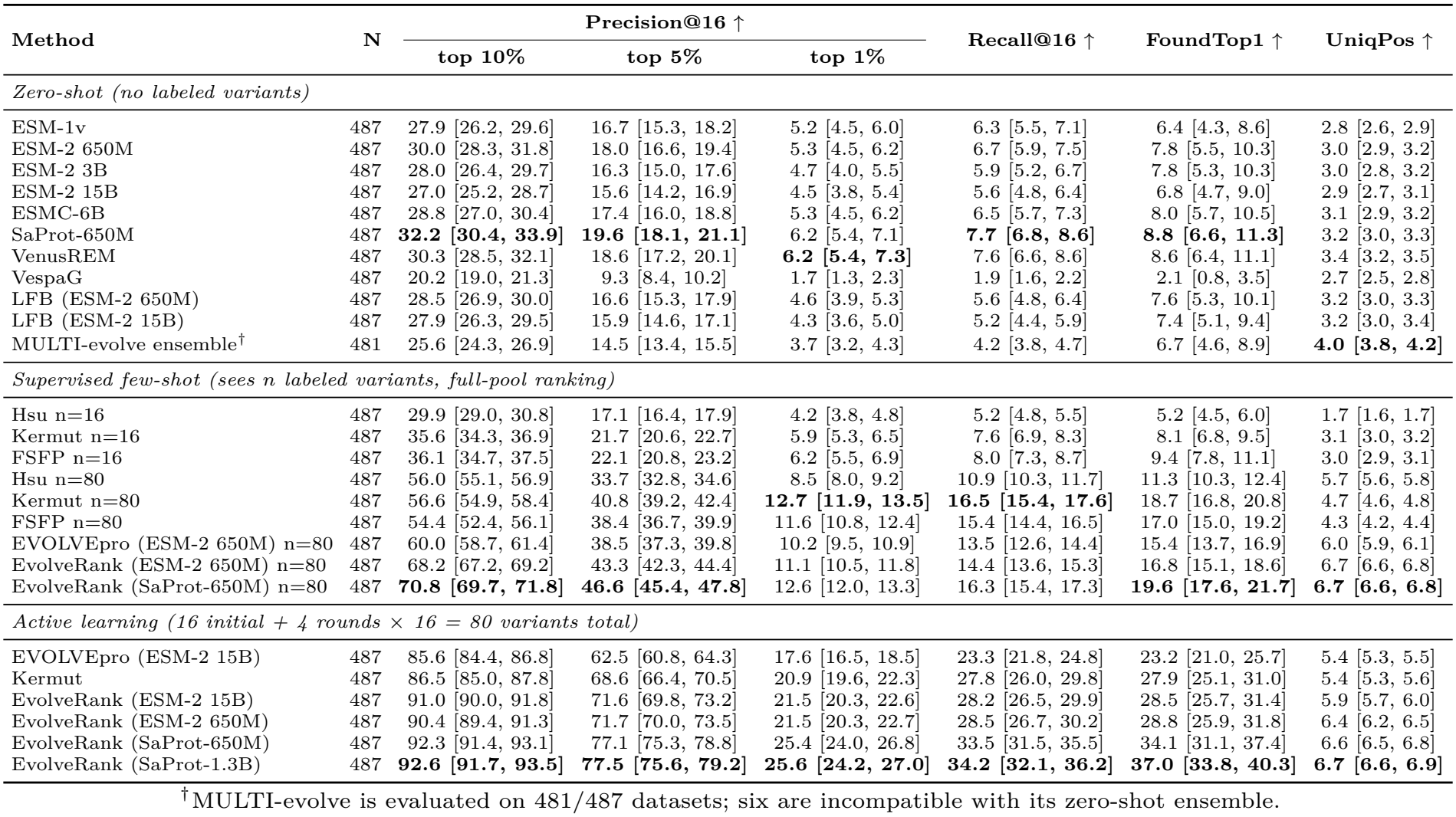
**Benchmark results on the beneficial single-point mutation identification task (Ladder A)**, across 487 deep mutational scanning datasets, stratified by methodological regime. For each dataset a method nominates a set of 16 candidate variants; reported values are means across datasets, with 95% bootstrap confidence intervals (1,000 resamples) given in brackets. Boldface denotes the best value within each regime. Rows within each regime are grouped by method family and label budget, not ordered by performance. The four active-learning EvolveRank rows differ only in the frozen embedding; ESM-2 15B is the default.

**Table 3.** Constructing higher-order variants (Ladder B). Each method is trained on single and double mutants and must rank held-out variants of mutational order ≥ 3 (44 landscapes; values are per-dataset means over 10 replicate splits with 95% bootstrap CIs). The landscapes are split at the median into an additive half and an epistatic half, using the fraction of reciprocal-sign epistatic motifs (a GraphFLA topographical measure). The final row of each block is a minimum-rank ensemble of Kermut and EvolveRank. Boldface marks the best point estimate per column within each block (within-block differences fall inside overlapping CIs).

| **Method** | **N** | **Precision@16 ↑** |  |  | **Recall@16 ↑** | **FoundTop1 ↑** |
|  |  | **top 10%** | **top 5%** | **top 1%** |  |  |
|---|---|---|---|---|---|---|
| *All landscapes (reciprocal-sign epistasis 0.00–0.34)* |  |  |  |  |  |  |
| Additive regression | 44 | 40.0 [34.3, 46.5] | 25.3 [21.2, 30.1] | 8.0 [6.6, 9.6] | 41.2 [35.3, 47.3] | 58.0 [48.6, 68.4] |
| MULTI-evolve | 44 | 39.9 [34.1, 46.5] | 24.9 [20.8, 29.9] | 7.9 [6.4, 9.7] | 41.2 [35.3, 47.4] | 58.9 [49.3, 68.9] |
| Kermut | 44 | 41.3 [34.8, 48.4] | 26.0 [21.4, 31.0] | 8.2 [6.7, 9.9] | 42.1 [35.8, 48.4] | 59.1 [50.5, 68.6] |
| EVOLVEpro (ESM-2 15B) | 44 | 37.2 [31.8, 43.6] | 23.3 [19.6, 27.9] | 7.2 [5.8, 8.9] | 37.3 [32.1, 42.6] | 54.3 [45.7, 63.6] |
| EvolveRank (ESM-2 15B) | 44 | 39.8 [34.5, 46.2] | 24.8 [20.9, 29.6] | 7.7 [6.3, 9.5] | 40.5 [35.0, 46.5] | 56.8 [47.9, 66.6] |
| Kermut + EvolveRank (ESM-2 15B) | 44 | **41.9 [35.8, 48.6]** | **26.6 [22.2, 31.4]** | **8.3 [6.8, 10.0]** | **43.0 [37.1, 49.4]** | **59.5 [50.2, 69.5]** |
| *More additive half (reciprocal-sign epistasis 0.00–0.19)* |  |  |  |  |  |  |
| Additive regression | 22 | 52.4 [45.9, 58.9] | 33.0 [28.4, 38.6] | 10.0 [8.5, 11.9] | 51.8 [44.0, 59.7] | 69.5 [59.1, 80.0] |
| MULTI-evolve | 22 | 51.8 [45.6, 58.9] | 32.2 [27.6, 38.2] | 9.9 [8.2, 12.0] | 51.4 [42.6, 59.9] | 70.0 [58.2, 80.5] |
| Kermut | 22 | **54.2 [47.2, 62.6]** | **34.4 [28.8, 41.1]** | **10.5 [8.7, 12.6]** | **53.7 [45.3, 61.7]** | **70.5 [59.5, 80.0]** |
| EVOLVEpro (ESM-2 15B) | 22 | 45.9 [39.0, 53.4] | 28.6 [23.8, 34.3] | 8.4 [6.6, 10.7] | 44.0 [36.8, 51.3] | 59.5 [49.5, 68.6] |
| EvolveRank (ESM-2 15B) | 22 | 48.8 [42.2, 56.5] | 30.2 [25.4, 36.2] | 9.0 [7.2, 11.3] | 47.9 [39.9, 56.2] | 61.4 [48.6, 72.7] |
| Kermut + EvolveRank (ESM-2 15B) | 22 | 53.5 [47.4, 60.9] | 33.9 [29.2, 39.9] | 10.3 [8.6, 12.4] | 53.4 [45.5, 61.5] | 70.0 [59.5, 80.5] |
| *More epistatic half (reciprocal-sign epistasis 0.20–0.34)* |  |  |  |  |  |  |
| Additive regression | 22 | 27.6 [20.9, 34.8] | 17.6 [12.7, 22.9] | 5.9 [4.0, 8.0] | 30.5 [23.8, 37.4] | 46.4 [32.7, 60.0] |
| MULTI-evolve | 22 | 28.0 [21.1, 35.1] | 17.5 [12.6, 22.8] | 5.9 [4.0, 7.9] | 31.1 [24.3, 38.3] | 47.7 [33.6, 61.8] |
| Kermut | 22 | 28.3 [20.8, 36.5] | 17.6 [12.3, 23.1] | 6.0 [4.0, 8.2] | 30.6 [23.1, 37.8] | 47.7 [34.5, 60.9] |
| EVOLVEpro (ESM-2 15B) | 22 | 28.6 [22.0, 35.5] | 18.0 [13.3, 23.0] | 6.0 [4.1, 8.2] | 30.5 [24.2, 36.7] | 49.1 [35.5, 62.7] |
| EvolveRank (ESM-2 15B) | 22 | **30.8 [23.8, 38.4]** | 19.3 [14.3, 24.6] | **6.4 [4.5, 8.6]** | **33.1 [26.4, 39.7]** | **52.3 [39.1, 65.5]** |
| Kermut + EvolveRank (ESM-2 15B) | 22 | 30.3 [22.7, 38.5] | **19.3 [14.1, 24.9]** | 6.3 [4.3, 8.6] | 32.6 [25.4, 39.9] | 49.1 [35.9, 62.7] |

**Table 4.**
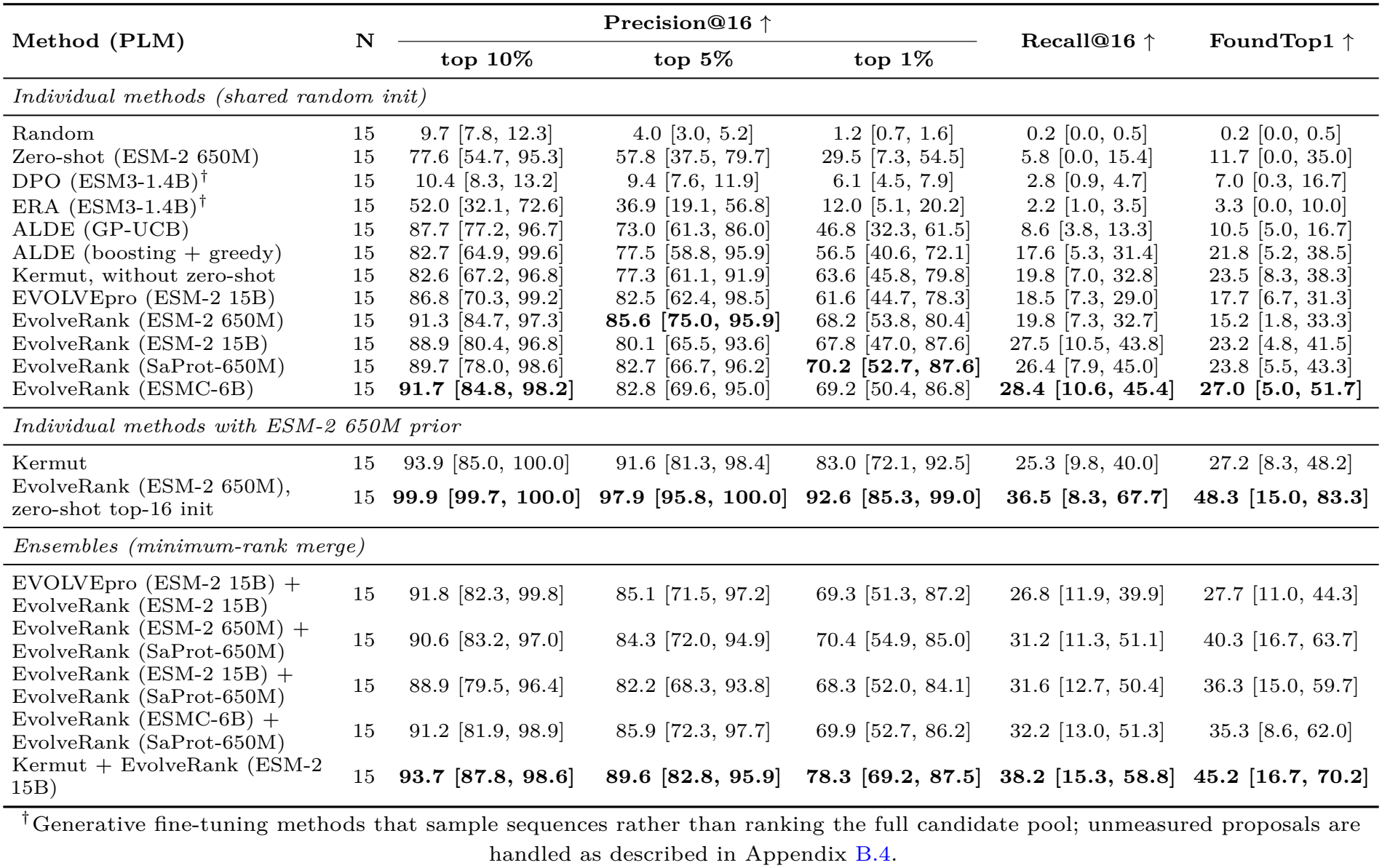
Lattice benchmark, averaged over protein family. 6 protein families equally weighted (DHFR, GB1, ParD2, ParD3, TEV, TrpB; the 10 TrpB landscapes pooled). In the *ESM-2 650M prior* block, both methods use ESM-2 650M zero-shot scores, but Kermut only as its GP mean (keeping the shared random initialization), while warm-started EvolveRank replaces the initial variants with the zero-shot top-16. Ensembles merge the two rankings by minimum rank (where Kermut uses its ESM-2 650M zero-shot prior unless marked otherwise). Values are means over families with 95% bootstrap CIs (1,000 resamples); **N** = landscapes contributing. Boldface: best per column within each block.

| **Method (PLM)** | **N** | **Precision@16** ↑ |  |  | **Recall@16** ↑ | **FoundTop1** ↑ |
|  |  | **top 10%** | **top 5%** | **top 1%** |  |  |
|---|---|---|---|---|---|---|
| *Individual methods (shared random init)* |  |  |  |  |  |  |
| Random | 15 | 9.7 [7.8, 12.3] | 4.0 [3.0, 5.2] | 1.2 [0.7, 1.6] | 0.2 [0.0, 0.5] | 0.2 [0.0, 0.5] |
| Zero-shot (ESM-2 650M) | 15 | 77.6 [54.7, 95.3] | 57.8 [37.5, 79.7] | 29.5 [7.3, 54.5] | 5.8 [0.0, 15.4] | 11.7 [0.0, 35.0] |
| DPO (ESM3-1.4B)<sup>†</sup> | 15 | 10.4 [8.3, 13.2] | 9.4 [7.6, 11.9] | 6.1 [4.5, 7.9] | 2.8 [0.9, 4.7] | 7.0 [0.3, 16.7] |
| ERA (ESM3-1.4B)<sup>†</sup> | 15 | 52.0 [32.1, 72.6] | 36.9 [19.1, 56.8] | 12.0 [5.1, 20.2] | 2.2 [1.0, 3.5] | 3.3 [0.0, 10.0] |
| ALDE (GP-UCB) | 15 | 87.7 [77.2, 96.7] | 73.0 [61.3, 86.0] | 46.8 [32.3, 61.5] | 8.6 [3.8, 13.3] | 10.5 [5.0, 16.7] |
| ALDE (boosting + greedy) | 15 | 82.7 [64.9, 99.6] | 77.5 [58.8, 95.9] | 56.5 [40.6, 72.1] | 17.6 [5.3, 31.4] | 21.8 [5.2, 38.5] |
| Kermut, without zero-shot | 15 | 82.6 [67.2, 96.8] | 77.3 [61.1, 91.9] | 63.6 [45.8, 79.8] | 19.8 [7.0, 32.8] | 23.5 [8.3, 38.3] |
| EVOLVEpro (ESM-2 15B) | 15 | 86.8 [70.3, 99.2] | 82.5 [62.4, 98.5] | 61.6 [44.7, 78.3] | 18.5 [7.3, 29.0] | 17.7 [6.7, 31.3] |
| EvolveRank (ESM-2 650M) | 15 | 91.3 [84.7, 97.3] | **85.6 [75.0, 95.9]** | 68.2 [53.8, 80.4] | 19.8 [7.3, 32.7] | 15.2 [1.8, 33.3] |
| EvolveRank (ESM-2 15B) | 15 | 88.9 [80.4, 96.8] | 80.1 [65.5, 93.6] | 67.8 [47.0, 87.6] | 27.5 [10.5, 43.8] | 23.2 [4.8, 41.5] |
| EvolveRank (SaProt-650M) | 15 | 89.7 [78.0, 98.6] | 82.7 [66.7, 96.2] | **70.2 [52.7, 87.6]** | 26.4 [7.9, 45.0] | 23.8 [5.5, 43.3] |
| EvolveRank (ESMC-6B) | 15 | **91.7 [84.8, 98.2]** | 82.8 [69.6, 95.0] | 69.2 [50.4, 86.8] | **28.4 [10.6, 45.4]** | **27.0 [5.0, 51.7]** |
| *Individual methods with ESM-2 650M prior* |  |  |  |  |  |  |
| Kermut | 15 | 93.9 [85.0, 100.0] | 91.6 [81.3, 98.4] | 83.0 [72.1, 92.5] | 25.3 [9.8, 40.0] | 27.2 [8.3, 48.2] |
| EvolveRank (ESM-2 650M), zero-shot top-16 init | 15 | **99.9 [99.7, 100.0]** | **97.9 [95.8, 100.0]** | **92.6 [85.3, 99.0]** | **36.5 [8.3, 67.7]** | **48.3 [15.0, 83.3]** |
| *Ensembles (minimum-rank merge)* |  |  |  |  |  |  |
| EVOLVEpro (ESM-2 15B) + EvolveRank (ESM-2 15B) | 15 | 91.8 [82.3, 99.8] | 85.1 [71.5, 97.2] | 69.3 [51.3, 87.2] | 26.8 [11.9, 39.9] | 27.7 [11.0, 44.3] |
| EvolveRank (ESM-2 650M) + EvolveRank (SaProt-650M) | 15 | 90.6 [83.2, 97.0] | 84.3 [72.0, 94.9] | 70.4 [54.9, 85.0] | 31.2 [11.3, 51.1] | 40.3 [16.7, 63.7] |
| EvolveRank (ESM-2 15B) + EvolveRank (SaProt-650M) | 15 | 88.9 [79.5, 96.4] | 82.2 [68.3, 93.8] | 68.3 [52.0, 84.1] | 31.6 [12.7, 50.4] | 36.3 [15.0, 59.7] |
| EvolveRank (ESMC-6B) + EvolveRank (SaProt-650M) | 15 | 91.2 [81.9, 98.9] | 85.9 [72.3, 97.7] | 69.9 [52.7, 86.2] | 32.2 [13.0, 51.3] | 35.3 [8.6, 62.0] |
| Kermut + EvolveRank (ESM-2 15B) | 15 | **93.7 [87.8, 98.6]** | **89.6 [82.8, 95.9]** | **78.3 [69.2, 87.5]** | **38.2 [15.3, 58.8]** | **45.2 [16.7, 70.2]** |

<sup>†</sup>Generative fine-tuning methods that sample sequences rather than ranking the full candidate pool; unmeasured proposals are handled as described in Appendix B.4.

### 3.3 Data sources and curation

All three tasks are assembled from previously published measurements; the per-category composition is given in Appendix table B.1. Ladder A combines ProteinGym [10], a MaveDB-derived collection [46], and the complete PhiX174 proteome mutagenesis of Wei et al. [47]. After deduplication by wild-type sequence, coverage and length filtering, and MMseqs2 [48] clustering at 30% identity within each property category, 487 assays remain, 96 of which measure function rather than stability. Ladder B’s 44 landscapes (spanning 31 protein families) are mined from SSMuLA [11], CombinGym [23], the GraphFLA catalog [45], and combinatorial assays in ProteinGym, MULTI-evolve and MaveDB, keeping only landscapes that yield at least 100 held-out higher-order variants in all 10 splits. Lattice’s 15 landscapes (spanning six protein families) come from the SSMuLA collection [11]. Appendix B details the filtering criteria, the alignments built for the alignment-based baselines, and the Ladder B split sampler.

## 4 EvolveRank: ranking mutations by pairwise comparison

EvolveRank is an ML-guided directed evolution method for identifying the very best variants of a target protein based on a small number of wet-lab measurements. Given a pool of *N* candidate variants, including *n* variants measured in the wet lab, and a protein language model, it returns a ranking of the pool. In iterative active-learning campaigns, the top *b* unmeasured candidates (*b* = 16 or 96) are measured in the wet lab, added to the measured set, and used to update the ranking in the next round (on fixed-split tasks such as Ladder B, EvolveRank is fitted once on the training set). At the end of the campaign, the top *k* candidates in the final ranking (*k* = 16 in our primary evaluation) are nominated for evaluation.

The EvolveRank approach (Figure 2) combines simple, off-the-shelf building blocks to address three practical challenges. First, protein activity measurements are highly sensitive to experimental conditions, while inactive variants often cluster near the assay floor and strong variants can saturate the readout, making direct regression to values from different measurements unreliable. Rather than directly predicting values, EvolveRank learns from pairs of measured variants to predict rankings, a property that is more robust to measurement variability. Second, the number of measured variants *n* is typically small (ranging from 16 to 80 in our primary experiments), which is far too low to fit a high-capacity model and orders of magnitude too low to update a language model by gradient descent. EvolveRank forms all 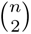 pairwise comparisons among the *n* measured variants, and the protein language model serves only as a frozen feature extractor, so EvolveRank fits just a small predictor rather than a fine-tuned network. These pairs share measured variants and are therefore not independent experimental observations. The number of measured variants remains *n*. Third, reasoning about pairs is expensive, since comparing every pair requires 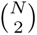 comparisons (3.2 × 10^7^ for a three-site library). Instead, EvolveRank uses a Swiss-system tournament with a logarithmic number of passes to compute a weak ranking, followed by a Bradley–Terry model to compute a strict ranking of all *N* variants.

**Fig. 2.**
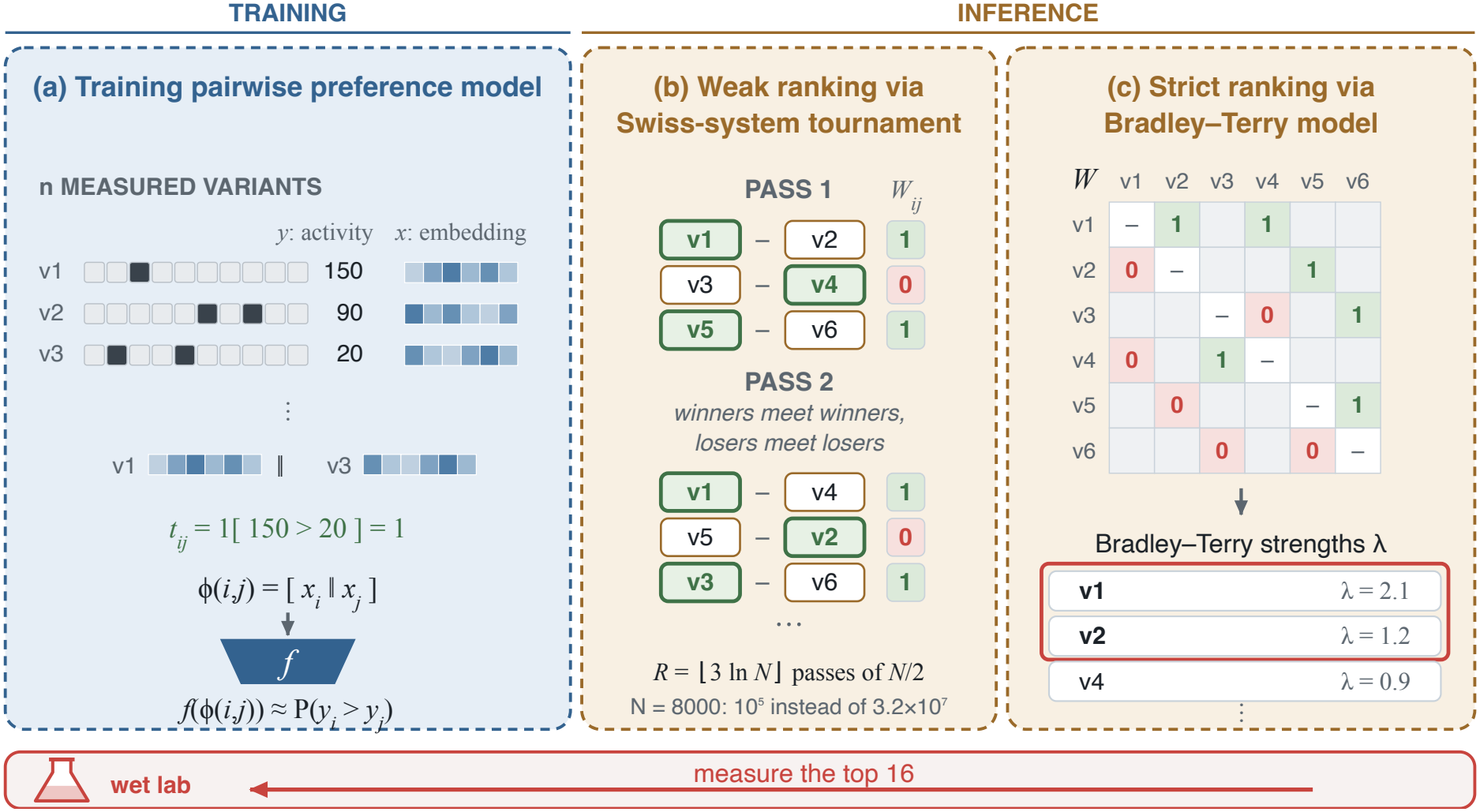
One round of EvolveRank. **(a)** Training. Each measured variant contributes an activity value *y* and a frozen language-model embedding *x*; every pair of measured variants becomes one training example, labeled by which member is more active, and a random forest *f* is fitted to predict that label from the concatenated embeddings *ϕ*(*i, j*). **(b)** Tournament inference. Rather than compare all 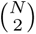 pairs, candidates play a Swiss-system tournament: in each pass every candidate is compared with one opponent, and candidates are re-sorted by their running points between passes, so that winners meet winners and losers meet losers. **(c)** Rank aggregation. The outcomes fill a win matrix *W* (green where the row variant won, red where it lost, gray where the pair was never compared) from which a Bradley–Terry model recovers a rating *λ* for every candidate. The top *b* unmeasured candidates (*b* = 16 in our primary benchmark, adaptable to assay throughput) are measured in the wet lab and added to the measured set, closing the loop.

### Pairwise preference model training

To learn which of two variants is more active without fitting raw assay values (Figure 2a), each variant *v_i_* is represented by a mean-pooled protein-language-model embedding (ESM-2 15B by default),

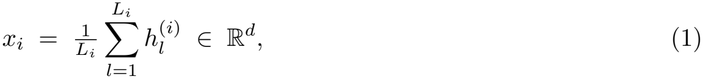

where *L_i_* is the number of residues, 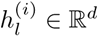 is the last-layer representation of residue *l* in the protein language model, and *d* is the width of that representation; the mean-pooling yields a vector of the same length across all variants, regardless of the number of residues. To construct a training set for the model, we form all 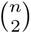 pairs of the *n* measured variants, and order the variants in each pair randomly. Each pair is then encoded as a concatenation of the embeddings,

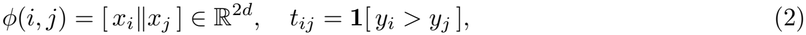

where ∥ denotes concatenation, *y_i_* is the measured property value of variant *v_i_*, and *t_ij_* is 1 when *y_i_ > y_j_* and 0 otherwise. The model is trained on these encodings to predict which variant in each pair has the higher measured value. Intuitively, because the labels *t_ij_* depend only on the relative ordering of *y_i_* and *y_j_*, training is invariant to any strictly monotonic rescaling or nonlinear compression of the assay readout. Formally, a random forest *f* : R^2^*^d^* → [0, 1] with 100 trees is trained on {(*ϕ*(*i, j*)*, t_ij_*)} so that *f* (*ϕ*(*i, j*)) estimates the probability P(*y_i_ > y_j_*).

### Weak ranking via Swiss-system tournament

Comparing all 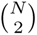 pairs of the variants by the pairwise preference model would be computationally expensive. Instead, we run a logarithmic number of passes of a Swiss-system tournament (Figure 2b). In each pass, the *N* variants are coupled into ⌊*N/*2⌋ pairs sorted by their running win totals, so winners increasingly face winners and comparisons concentrate among top contenders. Because concatenation *ϕ*(*i, j*) is not symmetric, each match is evaluated in both orientations and variant *v_i_* wins when *f* (*ϕ*(*i, j*)) *> f* (*ϕ*(*j, i*)), making every outcome invariant to pair ordering (Appendix E.1.2). We use *R* = ⌊3 ln *N* ⌋ passes, which corresponds to approximately two additional passes each time the number of variants doubles. For *N* = 8,000 (a three-site library) this amounts to 26 passes and about 1.0 × 10^5^ matches (2.1 × 10^5^ directional classifier calls), against 3.2 × 10^7^ pairs for an exhaustive, all-pairs round-robin. The pairing rule, handling of odd pool sizes, and exact formula for *R* are detailed in Appendix C.

### Strict ranking via Bradley–Terry model

The Swiss-system tournament provides a weak ranking of the *N* variants: with only *R* passes, many candidates tie on discrete win totals, and raw win counts treat defeating a weak variant the same as defeating a top contender. To obtain a strict ranking (Figure 2c), we use the Bradley–Terry model [41]. It assigns each variant *v_i_* a strength *λ_i_* ≥ 0 such that P(*i* ≻ *j*) = *λ_i_/*(*λ_i_* + *λ_j_*), where P(*i* ≻ *j*) denotes the probability of variant *v_i_* being ranked above variant *v_j_* by the pairwise preference model. The Swiss-system tournament results in an incomplete pairwise comparison matrix *W*, where *W_ij_* counts the number of comparisons variant *v_i_* won against variant *v_j_*. The strengths are then obtained as the fixed point of the standard minorization–maximization iteration [49],

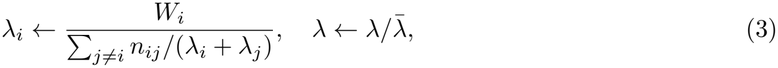

where *W_i_* = ∑*_j_ W_ij_* is the total number of comparisons where variant *v_i_* won, *n_ij_* = *W_ij_* + *W_ji_* is the number of comparisons between variants *v_i_* and *v_j_*, and *λ̅* is the mean strength, by which the strengths *λ* are rescaled after each update. Intuitively, a variant attains a high strength *λ_i_* by defeating opponents that themselves have high strengths *λ_j_*, breaking ties among top contenders (and outperforming raw win counts in Appendix E.1.2). In each active-learning round, the top *b* unmeasured variants (*b* = 16 or 96) are measured in the wet lab and added to the measured set (*n* ← *n* + *b*); after the final round, the top *k* variants with the highest strengths *λ_i_* (*k* = 16 in our primary evaluation) form the final nominations.

## 5 Experiments

We benchmark 17 methods across the three tasks of EvolveGym, under the budgets defined in Section 3: zero-shot methods, which use no labels from the target protein; supervised methods, trained on a fixed set of labeled variants; and active-learning methods, which start from 16 randomly drawn variants and acquire a further 64 over four rounds of 16 (Appendix D). The first three subsections report the three tasks at our primary setting (*k* = 16 nominations), and Section 5.4 analyzes sensitivity across nomination sizes (*k* = 4–96) and 480-measurement campaigns.

### 5.1 Finding beneficial single-point mutations (Ladder A)

#### Actively acquired labels outperform random ones

The three regimes show a clear progression as access to experimental data increases (Table 2). Zero-shot language models achieve up to 19.6% top-5% precision, led by the structure-aware language model SaProt-650M [50]. Adding 80 labeled variants more than doubles this, with EvolveRank using SaProt-650M embeddings strongest within the supervised regime at 46.6%. Active learning yields a further substantial gain under the same labeling budget: EvolveRank with SaProt-1.3B embeddings reaches 77.5% top-5% precision and 37.0% FoundTop1, the strongest configuration overall. The same active *>* supervised *>* zero-shot ordering holds across all six property categories (Appendix Figure E.1), so the trend is not driven by the stability-dominated composition of the benchmark. EvolveRank leads in five categories, with actively acquired Kermut leading only on the nine-dataset abundance set, and the largest gains occur on activity, binding, expression and organismal fitness—the categories where zero-shot priors are least informative and where measured values are least comparable between experiments. The UniqPos metric is similar for the strongest active-learning and fixed-data configurations, at 6.7 distinct positions among top-decile hits on average.

#### Ranking outperforms regression

With the ESM-2 15B backbone fixed, EvolveRank consistently outperforms its regression-based predecessor EVOLVEpro: top-5% precision (71.6% vs. 62.5%, *p* = 9.4 × 10^−45^), top-1% precision (21.5% vs. 17.6%) and FoundTop1 (28.5% vs. 23.2%, *p* = 1.8 × 10^−7^), under two-sided paired Wilcoxon signed-rank tests with Bonferroni correction. To assess whether active acquisition also improves Kermut, we evaluated it in the same active-learning loop: active acquisition substantially improves Kermut, while EvolveRank (ESM-2 15B) retains an advantage on top-10% and top-5% precision (71.6% vs. 68.6%, adjusted *p* = 1.5 × 10^−5^). On the strictest metrics (top-1% precision, Recall@16, and FoundTop1), the two methods perform comparably (within 0.6 percentage points; Appendix table E.1), before structure-aware SaProt embeddings improve EvolveRank further (Table 2).

#### Comparison with scalar ranking methods

We compare EvolveRank with XGBoost (rank:pairwise) and RankReg [36] (*α* = 0.8 and 1.0) on 487 Ladder A datasets, using identical frozen ESM-2 650M embeddings and the same randomly selected sets of 80, 160, or 240 measured variants, without adaptive acquisition. EvolveRank achieves the highest mean performance on all five metrics at every tested budget.

At 80 measurements, its top-5% Precision@16 is 43.34%, compared with 36.50% for XGBoost. EvolveRank and XGBoost are fitted on all measured variants; RankReg reserves 20% for early stopping. Full results and statistical comparisons are reported in Appendix E.1.1.

#### Component ablations

We evaluate EvolveRank’s components on 12 DMS datasets using ESM-2 15B embeddings, 10 simulations, and 80 measured variants, with wild type (WT) supplied as an additional reference. Replacing Bradley–Terry aggregation with raw win counts lowers all five reported metrics. With both training orientations included, concatenated embeddings outperform difference features on four metrics, with equal FoundTop1. Logistic regression and the tested multilayer perceptron (MLP) also perform worse than the random forest. Initial measurements are shared, but subsequent acquisitions may differ across different runs, so these ablations evaluate changes over the full campaign (Appendix E.1.2).

### 5.2 Assembling higher-order variants (Ladder B)

#### Epistasis determines which method wins

Across all 44 landscapes no learned method clearly outperforms the others: Kermut, additive regression, MULTI-evolve and EvolveRank all reach 39.8– 41.3% top-10% Precision@16 with overlapping bootstrap intervals, and the tie extends to Recall@16 and FoundTop1, while EVOLVEpro trails on every metric (37.2%; Table 3). This parity reflects how little a method can learn about higher-order epistasis from first- and second-order variants alone. Stratifying the 44 landscapes by each dataset’s fraction of reciprocal-sign epistatic motifs, however, reveals a systematic dependence: absolute performance falls sharply from the additive to the epistatic half, with top-10% precision dropping from roughly 52% to 30%, and the ordering of methods reverses. On the more additive half Kermut and additive regression lead, with Kermut recovering 53.7% of the true top-16 variants and achieving a mean FoundTop1 of 70.5%. On the more epistatic half EvolveRank is the best individual method on all five metrics, including 33.1% Recall@16 and 52.3% FoundTop1.

#### An ensemble removes the need to know the regime

Because the regime is rarely known in advance for a new target, we combine Kermut and EvolveRank with a minimum-rank ensemble (Appendix D.1). It closely matches the stronger specialist in each half—reaching 53.5% top-10% precision (vs. 54.2% for Kermut) on the additive half and 30.3% (vs. 30.8% for EvolveRank) on the epistatic half—while achieving the highest overall top-10% precision (41.9%) and Recall@16 (43.0%). Results with equal weighting of the 31 protein families are reported in Appendix table E.4; the relative ordering depends on the metric.

### 5.3 Searching a site-saturated library (Lattice)

The full comparison across the 15 landscapes, averaged over their six protein families, is reported in Table 4. Key findings are below.

#### Methods differ at the very top

On combinatorially complete landscapes every trained method except the two generative baselines (discussed below) places most of its 16 nominations within the top 10% of the landscape (Precision@16 above 82%). Methods also differ on the stricter metrics: precision within the top 1%, recall of the true top-16 variants, and whether the single best variant is found. This is evidence that metrics for this problem should be defined at the very top of the landscape rather than at its top 10%. Among methods that use no zero-shot prior, the minimum-rank EvolveRank ensembles lead both of the strictest metrics, reaching up to 32.2% Recall@16 and 40.3% FoundTop1, though no single pairing leads on both.

#### Zero-shot information improves top-variant recovery on Lattice

Adding the ESM-2 650M zero-shot prior to Kermut raises Precision@16 from 82.6% to 93.9% (top 10%), from 77.3% to 91.6% (top 5%), and from 63.6% to 83.0% (top 1%), and combining zero-shot-informed Kermut with EvolveRank reaches 38.2% Recall@16 and 45.2% FoundTop1. Warm-starting EvolveRank with ESM-2 650M zero-shot top-16 predictions instead of a random batch similarly raises its top-1% precision from 68.2% to 92.6% (48.3% FoundTop1). We report this as a caution rather than a recommendation: the standalone zero-shot scorer varies enormously across these six protein families (29.5% top-1% precision, 95% CI [7.3, 54.5]), so the gain may not transfer to a new target.

#### Preference-optimization baselines do not transfer to this measurement budget

ERA and DPO fall well short here—at 52.0% and 10.4% top-10% precision, respectively (with DPO near the 9.7% random floor)—but both were developed and evaluated at 384 measured variants in rounds of 96, so the 16-per-round budget of this benchmark lies outside the regime for which they were tuned. Additional comparisons with passive MLDE and ALDE at 80 measurements, as well as evaluation under the original 480-measurement SSMuLA protocol (where EvolveRank also exceeds MLDE and ALDE), are reported in Appendices E.3.1 and E.3.2.

### 5.4 Sensitivity to nomination size

In practice, the number of variants nominated for downstream follow-up (*k*) often differs from the per-round screening batch size (*b*): a campaign may test 16-variant batches or 96-well plates per round with a fast screening assay (*b* = 16 or 96), yet select only *k* = 4–16 final candidates for costly, detailed experimental characterization, or carry forward only a few single-point hits to keep combinatorial recombination tractable. We therefore examine how performance and relative method rankings change with the final nomination size *k*. We evaluate *k* ∈ {4, 8, 16} across all three tasks, and extend the analysis to 8–96 nominations for the 480-measurement campaigns on Ladder A and Lattice. Within each experimental setting, all nomination sizes use the same final model rankings, without additional training or acquisition.

Some conclusions remain stable across nomination sizes. On Ladder A at 80 measurements, EvolveRank with SaProt-1.3B achieves the highest mean across all six metrics and all tested nomination sizes among the configurations evaluated. On Ladder B and Lattice, however, the leading configuration can depend on nomination size and metric (Appendix table E.15). For example, on Lattice at 480 measurements, EvolveRank with SaProt-650M achieves higher mean top-1% precision than Kermut when nominating 16 variants (97.0% versus 94.2%), whereas Kermut achieves higher precision when nominating 96 variants (77.0% versus 73.2%; Appendix table E.14).

Across *k* = 4, 8, 16, the complete method ordering remains unchanged for top-1% precision, Recall@*k*, and FoundTop1 on Ladder A at 80 measurements, but changes for the different metrics on Ladder B and on Lattice at 80 measurements (Appendix table E.15). These patterns suggest complementary strengths: methods may differ in their ability to concentrate excellent variants at the very top of their ranking versus identify a broader set of promising candidates. Evaluating multiple nomination sizes therefore helps identify methods suited to different experimental requirements. Comparisons across measurement budgets additionally reflect changes in acquisition batch size, and differences in mean ordering do not by themselves establish statistical significance. Full results and confidence intervals are provided in Appendix E.4.

## 6 Conclusions

### We report the following key findings

Unless stated otherwise, these refer to the primary evaluation with 16 final nominations, using 80 measurements for Ladder A and Lattice and the fixed training splits for Ladder B. (1) Active learning substantially improves the identification of high-fitness single-point mutations, raising EvolveRank’s top-5% precision from 46.6% with random measurements to 77.1% with adaptive acquisition under the same 80-measurement budget and SaProt-650M backbone. (2) On Ladder A, under matched backbones and budgets, pairwise ranking consistently outperforms matched regression (EVOLVEpro) and fixed-budget scalar ranking baselines, with further gains from structure-aware representations. (3) On the multi-point settings no single method dominates. In building higher-order variants from measured singles and doubles (Ladder B), a Gaussian process (Kermut) and an additive model lead where mutational effects add up, whereas EvolveRank leads under reciprocal-sign epistasis where mutations interact strongly; a minimum-rank ensemble of Kermut and EvolveRank closely matches whichever specialist is stronger without needing to know the regime in advance. (4) When iteratively searching combinatorial libraries at a few chosen sites (Lattice), almost every trained method finds good variants in the top 10% of the library. The real differences appear only when looking for the very best variants, such as the top 1% or the single best sequence overall. When starting from random initial measurements, rank-based ensembles find the single best variant most often (in up to 40.3% of campaigns without a zero-shot prior, and 45.2% when combined with zero-shot-informed Kermut). Guiding the search with zero-shot predictions from a protein language model further improves precision within the top 1%, although the benefit varies widely from one protein to another. (5) Finally, when we vary how many final candidates are nominated for testing (from *k* = 4 to 96), EvolveRank remains the strongest method for single-point mutations, whereas for multi-mutant libraries the best method depends on whether an experiment tests only a few candidates or dozens.

### Three key limitations remain

First, the two multi-point tasks rest on 44 combinatorial multi-mutant landscapes (Ladder B, testing extrapolation from single and double mutants) and 15 combinatorially complete site-saturated landscapes (Lattice, testing closed-loop search), several of them measuring the same protein; more measured landscapes will be needed to sharpen these conclusions and both tasks state the criteria a new landscape must meet. Second, the large gains from the zero-shot model rest on a signal whose quality varies from one target to the next, so they may not carry over to a new protein. Third, while posing variant selection as pairwise ranking improves robustness to assay scale shifts and floor or saturation effects at small budgets, EvolveRank’s Bradley–Terry scores do not provide calibrated predictive uncertainty; unlike Gaussian-process Bayesian optimization, its active loop selects top-ranked candidates greedily rather than explicitly trading off exploration and exploitation, motivating future uncertainty-aware pairwise acquisition rules or hybrids of Gaussian processes and pairwise ranking.

By showing what is achievable when only tens of variants can be measured per round, this study demonstrates that small-but-smart experimental libraries provide sufficient information for ML-guided directed evolution. Moreover, rank-based ensembles offer reliable performance across proteins with and without strong epistasis—a property rarely known in advance for a new target—moving ML-guided engineering closer to the many proteins still engineered by hand.

## Acknowledgments

Funded by the European Union. This work was supported by the European Union’s Horizon Europe Framework Programme under Grant Agreement No. 101136607 (CLARA), by ERC grant FRONTIER (No. 101097822), and by the European Union’s Horizon Europe research and innovation programme under Grant Agreement No. 101120237 (ELIAS). It was further co-funded by the European Union under the Programme Johannes Amos Comenius of the Ministry of Education, Youth and Sports of the Czech Republic through the project “Center for Artificial Intelligence and Quantum Computing in System Brain Research” (reg. no. CZ.02.01.01/00/23_029/0008437), the national complement to CLARA. It was also co-financed with the state support of the Technology Agency of the Czech Republic within the National Centres of Competence Programme (project RETEMED, No. TN02000122). This research was funded by the European Union’s Horizon Europe programme under the Marie Skłodowska-Curie grant agreement No. 101226960 (ELEGANCE). Views and opinions expressed are, however, those of the author(s) only and do not necessarily reflect those of the European Union, the European Research Executive Agency or the European Research Council Executive Agency. Neither the European Union nor the granting authorities can be held responsible for them. Compute resources and infrastructure were supported by the Ministry of Education, Youth and Sports of the Czech Republic through the e-INFRA CZ (ID: 90254) and by the European Union’s Horizon Europe project CLARA (No. 101136607). We acknowledge VSB – Technical University of Ostrava, IT4Innovations National Supercomputing Center, Czech Republic, for awarding this project access to the Karolina supercomputer (OPEN-37-3).

## AI use statement

In this work, we used generative AI tools (Claude and Claude Code, Anthropic). The EvolveGym benchmark and the EvolveRank method are our own design; we implemented them with the help of Claude Code from our specification. We used generative AI tools for writing and editing code and for generating figures and plots from our results. We did not use generative AI tools to generate or modify the underlying data: all measurements come from previously published deep mutational scanning studies, and where AI-written code assembled, cleaned and reformatted the datasets we specified the criteria and verified the resulting composition ourselves. Generative AI was not used to propose or refine our hypotheses, to design the benchmark tasks, metrics or experimental protocol, to interpret the results, or to generate synthetic data, and the work contains no AI-assisted mathematical claims or proofs. Additionally, we used generative AI tools for literature search and for drafting, editing, and reorganizing the manuscript text. We have reviewed all AI-assisted work: we read and tested the code before running it, chose the datasets and protocols and ran the experiments ourselves, and verified the reported results and citations against the underlying data and the original sources. We take responsibility for the final content of this work, including text, claims or artifacts produced with the aid of generative AI.

## Reproducibility Statement

EvolveGym is built entirely from previously published deep mutational scanning data. The tasks, budgets, splits, and metrics are defined in Section 3, with the dataset curation, filters, and split sampler in Appendix B; the statistical protocol (95% bootstrap confidence intervals and the paired Wilcoxon tests with Bonferroni correction) is described in Section 5 and Appendix E. EvolveRank’s implementation and random seeds are given in Appendix C; all baselines and embeddings are described in Appendix D and table D.1. The benchmark code, dataset metadata, fixed replicate splits, and precomputed summary results that reproduce the reported tables are available at https://github.com/manaseli/EvolveGym; the standalone EvolveRank implementation is available at https://github.com/manaseli/EvolveRank.

## Appendix

## A Comparison to existing benchmarks

To compare methods for ML-guided directed evolution, a benchmark has to satisfy three requirements at once. Its data must be wet-lab measurements rather than *in-silico* oracles, since a method that exploits the quirks of an *in-silico* landscape tells us nothing about a real campaign. Its regime coverage must include both single-point mutations under broad positional coverage, where beneficial mutations are discovered, and multi-point variants, where they are combined; no single assay provides both, so a benchmark has to draw on several. And its metric must reward recovering the few best variants within a fixed screening budget, because that is the only quantity a campaign consumes. table A.1 assesses existing benchmarks against these requirements.

The established fitness-prediction suites meet the first requirement and part of the second, but not the third. ProteinGym [10] aggregates 217 measured substitution DMS assays, and FLIP, FLIP2, TAPE and PEER [19–22] likewise use measured data, evaluating fitness predictions using rank correlation and other metrics. ProteinGym’s top-decile recall rewards recovering hundreds to thousands of variants. ProteinGym’s supervised track trains on roughly 80% of each assay under five-fold cross-validation, an order of magnitude more labels than a campaign has. FLEXS [25] is the one widely used closed-loop framework and does evaluate along budget and round axes, but almost all of its landscapes are *in-silico* oracles, so it does not meet the first requirement instead. The combinatorial collections sit on the other side of the trade-off: CombinGym [23] curates 14 measured multi-mutant landscapes across 9 proteins, and Li et al. [11] evaluate ML-guided directed evolution across 16 combinatorial landscapes under campaign-style, budget-limited metrics, but both are confined to the combinatorial regime and to a small number of target proteins, predominantly TrpB in the latter case.

EvolveGym evaluates methods under experimental conditions that complement standard fitness-prediction benchmarks. ProteinGym’s supervised protocol asks how accurately a model predicts held-out fitness given measurements of most of a landscape. EvolveGym’s sequential tasks instead ask which variants a method can identify when measurements must be selected under a limited experimental budget. Comparing zero-shot predictions, training on randomly selected measurements, and adaptive acquisition quantifies the benefit of collecting experimental data and using them to guide subsequent rounds. Ladder B addresses a complementary design question: given measurements of single and double mutants, which higher-order combinations should be nominated? Evaluating methods on the same landscapes under shared protocols makes it possible to identify which methods are best suited to each experimental setup.

FLIP, FLIP2, and CombinGym also evaluate generalization from lower-order to higher-order mutants, and FLIP2 and CombinGym use normalized discounted cumulative gain (NDCG) to emphasize highly ranked variants [19, 20, 23]. In concurrent work, Ding et al. [15] evaluate budget-matched variant selection (spanning 20–500 measurements, including 96-variant screens and active learning on a 27-assay subset) across ProteinGym’s 217 assays, comparing existing zero-shot scorers and regression-based active learners, without evaluating pairwise ranking methods or separating single-mutant discovery from higher-order (≥ 3) assembly and site-saturated libraries. EvolveGym’s contribution therefore lies in the combined evaluation of experimental data availability, acquisition protocols, and small final nomination sets across its three tasks.

No prior benchmark therefore satisfies all three requirements simultaneously. EvolveGym does not contribute new measurements; every landscape it uses has been published before. It evaluates methods at a scale—487 assays alongside 44 multi-mutant and 15 combinatorially complete landscapes—at which a conclusion is not an artifact of which handful of proteins a paper happened to pick.

**Table A.1.** Existing benchmarks for protein fitness prediction and ML-guided directed evolution. Rows, in order: ProteinGym [10], FLIP and FLIP2 [19, 20], TAPE [21], PEER [22], FLEXS [25], CombinGym [23], Li et al. [11], whose landscapes are predominantly TrpB libraries and are released as the SSMuLA collection that supplies 15 of our Lattice and 15 of our Ladder B landscapes, and Ding et al. [15], who evaluate budget-matched decision policies across ProteinGym’s 217 assays. ✓ = supported, (✓) = partially supported, × = not supported; *# sets* counts assays or landscapes as each benchmark defines them (mutational-landscape splits for FLIP/FLIP2, excluding proteome-wide Meltome); for EvolveGym, 487 single-point mutation assays, 44 multi-mutant landscapes and 15 combinatorially complete landscapes. *Prot.* counts distinct target proteins (unique wild-type sequences for EvolveGym), which is what limits how far a result generalizes. *Measured*: scores are wet-lab measurements rather than *in-silico* oracles. *Regime*: single-point mutations under broad positional coverage; higher-order multi-mutants; combinatorially complete site-saturated libraries. *Top-variant*: methods are scored on recovery of the few best variants under a fixed screening budget rather than on ordering the whole landscape. ProteinGym’s Top-*K* recall is top-focused but set at the top decile, and its supervised track trains on ∼80% of each assay under five-fold cross-validation, far more labels than a campaign has. EvolveGym is the first to combine measured data, all three regimes, and a budget-limited top-variant metric.

| **Benchmark** | **# sets** | **Prot.** | **Measured** | **Regime** |  |  | **Top-variant** |
|  |  |  |  | **Single** | **Multi** | **Site-sat.** |  |
|---|---|---|---|---|---|---|---|
| ProteinGym | 217 | 187 | ✓ | ✓ | (✓) | × | (✓) |
| FLIP / FLIP2 | 12 + 16 | 9 | ✓ | × | ✓ | ✓ | × |
| TAPE | 1 | 1 | ✓ | (✓) | (✓) | × | × |
| PEER | 3 | 3 | ✓ | ✓ | (✓) | (✓) | × |
| FLEXS | 3 | 3 | × | × | ✓ | × | ✓ |
| CombinGym | 14 | 9 | ✓ | × | ✓ | × | × |
| Li et al. (2025) | 16 | 7 | ✓ | × | ✓ | ✓ | ✓ |
| Ding et al. (2026) | 217 | 187 | ✓ | ✓ | (✓) | × | ✓ |
| **EvolveGym** (ours) | 487 + 44 + 15 | 516 | ✓ | ✓ | ✓ | ✓ | ✓ |

## B Benchmark construction

table B.1 summarizes the composition of the three tasks. Ladder A is broken down by the property each assay measures, because that composition is inherited from the public deep mutational scanning record rather than chosen: stability assays make up 80% of it, and the 96 assays measuring activity, binding, expression, abundance or organismal fitness are the ones where evolutionary priors are least informative. The subsections below give the filters, alignments and split construction behind each task.

**Table B.1.** Composition of EvolveGym. Ladder A is broken down by the property each assay measures; Ladder B and Lattice are reported per task. *Variants* and *Length* are medians per dataset. Stability assays dominate Ladder A (80%), which reflects the composition of the public deep mutational scanning record rather than a design choice; we therefore report top-5% Precision@16 stratified by property (Figure E.1) so that the functional categories are not hidden inside the average.

| **Task / property** | **# sets** | **Variants** | **Length** | **Assay measures** |
|---|---|---|---|---|
| **Ladder A: single-point mutations** |  |  |  |  |
| Stability | 391 | 1,059 | 56 | Thermostability or proteolysis |
| Organismal fitness | 50 | 5,576 | 317 | Growth- or enrichment-based selection |
| Activity | 17 | 6,227 | 402 | Specific molecular activity |
| Binding | 10 | 2,882 | 157 | Binding affinity or interaction |
| Expression | 10 | 5,220 | 298 | Surface expression or insertion |
| Abundance | 9 | 5,843 | 313 | Intracellular protein abundance |
| Subtotal | 487 | 1,158 | 62 |  |
| **Ladder B: higher-order multi-mutants** |  |  |  |  |
| All landscapes | 44 | 8,692 | 242 | Enzyme activity, binding, fluorescence, … |
| **Lattice: site-saturated libraries** |  |  |  |  |
| Three positions | 12 | 7,886 | 390 | Enzyme activity and binding |
| Four positions | 3 | 159,128 | 236 | Enzyme activity and binding |

### B.1 Ladder A: assay selection

We integrated deep mutational scanning substitution assays from three public sources: ProteinGym [10], the MaveDB-derived collection [46], and the complete PhiX174 genome and proteome mutagenesis dataset of Wei et al. [47]. Datasets were deduplicated by target (wild-type) sequence, retaining the version with higher overall single-mutant coverage.

We then filtered on single-mutant coverage. Stability datasets were required to have at least 90% coverage, while the functional categories (Activity, Binding, Abundance, Expression and Organismal Fitness) required at least 70%; the looser threshold retains functional assays, which are scarcer and less completely measured than stability assays. Sequences shorter than 30 amino acids were excluded.

To avoid inflated performance estimates arising from homologous datasets, we clustered with MMseqs2 [48] at 30% sequence identity and 80% coverage, retaining for each cluster the dataset with the highest single-mutant coverage. Clustering was performed independently within each property category. Ten non-redundant PhiX174 proteome assays (excluding gpA*, an exact C-terminal substring of gpA) passed the coverage and length filters (≥ 98% coverage) and formed singleton clusters, confirming that they are non-redundant with the existing datasets. The final collection comprises 487 datasets across six property categories (table B.1).

### B.2 Multiple sequence alignments

Alignment-based predictors require evolutionary context, which we assembled as follows. For datasets originating from ProteinGym we used the official ProteinGym alignments [10], generated with jackhmmer against UniRef100 using a per-dataset optimized inclusion bit-score. For the MaveDB-derived datasets and the PhiX174 assays, for which no curated alignment is available, we generated alignments de novo with jackhmmer [51] (5 iterations, fixed inclusion threshold of 0.5 bits per residue) against UniRef100 [52], downloaded April 2026, followed by the EVE post-processing filters [53]: sequences with more than 50% gaps across columns with at least 70% residue occupancy were removed, while all query match columns were retained in the resulting .a2m alignments. Separately, LFB uses its own MMseqs2 alignments against UniRef50 rather than these jackhmmer/UniRef100 alignments.

### B.3 Ladder B: split construction

The 44 landscapes are mined from SSMuLA [11] (15), CombinGym [23] (7), the GraphFLA catalog [45] (3), and combinatorial assays curated in ProteinGym, MULTI-evolve, and MaveDB, together with one CH65 combinatorial library (CH65-comblib) (19), deduplicated across overlapping assays (spanning 31 distinct target sequences). A dataset was kept only if a low-*N* split was feasible, meaning that at least 100 variants of order ≥ 3 whose constituent single mutations are all measured were reachable in every replicate, excluding landscapes with degenerate or floor-heavy splits or low replicate diversity.

We generate 10 replicate splits per dataset. Each split is defined by a pool of single mutations, built by a connected sampler that shuffles the order-≥ 3 variants and adds their constituent single mutations one variant at a time, until the pool covers at least 100 order-≥ 3 variants; a variant is *covered* when all of its constituent single mutations are in the pool. The training set is then every single mutant in the pool together with every double mutant whose two constituents are both in the pool, and the test set is every order-≥ 3 variant that the pool covers.

Across the 44 datasets and 10 splits per dataset, the median training-set size is 88 variants (mean 181.43; interquartile range 63–233.25; range 33–1,066). The training and nomination pools are disjoint, so no final nomination has been measured during training.

### B.4 Lattice: landscape roster

The 15 site-saturated landscapes are taken from SSMuLA [11], in which all 20 amino acids are measured at each of *K* sites. Twelve are three-site landscapes (20^3^ = 8,000 variants): DHFR [54], ParD2 and ParD3 [55], and TrpB3A–TrpB3I [56]. Three are four-site landscapes (20^4^ = 160,000 variants): GB1 [44], TEV [57] and TrpB4 [56]. Measured coverage is at least 0.93 in every case, and each landscape was verified against its primary deposit.

#### Handling missing fitness values

All methods except ERA and DPO select their evaluated nominations from variants with recorded experimental fitness. ERA and DPO may generate variants without recorded fitness. Each such proposal consumes one acquisition slot and is not replaced. For subsequent training, it is assigned a penalty energy of 10, following the ERA implementation. During evaluation, it contributes no hit to Precision@16, whose denominator remains 16. This treatment reflects missing data, not experimental evidence that the variant is inactive.

## C EvolveRank implementation details

### Number of passes

The number of Swiss passes is

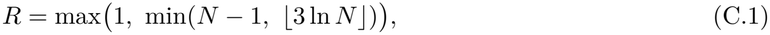

where *N* is the size of the candidate pool and the two guards ensure at least one pass and never more than the *N* − 1 passes a full round-robin would need. Both bind only for pools of fewer than five candidates (*N* ≤ 4) and are therefore inactive in every experiment reported here, which is why the main text quotes the unguarded *R* = ⌊3 ln *N* ⌋.

### Pairing within a pass

In each pass, candidates are sorted by their running points, with one point awarded per win and a free point awarded for a bye—the candidate left unpaired when *N* is odd—and adjacent candidates in the sorted order are paired; if a pair has already met, a single swap with the next-ranked candidate is attempted to avoid a rematch (rare rematches remain possible). Sorting before pairing is what concentrates comparisons near the top of the order: after the first pass, candidates that have won tend to be matched against other winners, so the tournament spends its budget separating strong candidates from one another rather than re-establishing that strong candidates beat weak ones. Byes are excluded from the win matrix, so a candidate is never credited with a win it did not play for.

### Comparison rule and tie-breaking

A random forest classifier is not antisymmetric. Trained on pairs presented in a random orientation, it does not guarantee *f* (*ϕ*(*i, j*)) = 1 − *f* (*ϕ*(*j, i*)), so the winner of a comparison could otherwise depend on which variant happens to be written first. We therefore evaluate every comparison in both directions and declare that *i* beats *j* when *f* (*ϕ*(*i, j*)) *> f* (*ϕ*(*j, i*)). Equivalently, *i* beats *j* when the averaged preference 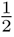 (*f* (*ϕ*(*i, j*)) + 1 − *f* (*ϕ*(*j, i*))) exceeds 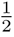, so the rule is the natural symmetrization of the classifier rather than an arbitrary choice of orientation. Exact ties, which are negligible for real-valued scores, are awarded to *j*. Evaluating both directions doubles the number of classifier calls per comparison, about 2.1 × 10^5^ rather than 1.0 × 10^5^ for a pool of *N* = 8000, but leaves the O(*N* ln *N*) scaling of the tournament unchanged.

### Fitting

The pairwise classifier is a scikit-learn random forest of 100 trees, using the Gini criterion, bootstrap sampling and max_features=None rather than the library default, so that every feature is considered at each split; all remaining settings are at library defaults. The Bradley–Terry fixed point is iterated until the *L*_2_ norm of the change in *λ* between successive iterations falls below 10^−8^, or for at most 100 iterations, whichever comes first, with a term *ε* = 10^−12^ added to each (*λ_i_* + *λ_j_*) to avoid division by zero. A candidate that won no comparison receives *λ_i_* = 0; such candidates tie at the bottom of the ranking and are never selected, since only the top *b* unmeasured candidates are measured. The RandomForestClassifier uses a fixed random_state=1, and the ten replicate splits are fixed and stored. In active learning (Ladder A and Lattice), the global NumPy RNG is seeded once with the replicate index at initial selection (thereby also governing training-pair orientations across rounds), and the Swiss tournament is seeded by the acquisition round index *j*. In fixed-split regimes (Ladder B and passive Ladder A), both training-pair orientations and the Swiss tournament are seeded by the replicate index. The same procedure is used for all three tasks, and only the candidate pool differs: every measured single mutant for Ladder A, the held-out variants of order ≥ 3 for Ladder B, and the full combinatorial library for Lattice.

## D Baseline methods

Each task draws on its own roster, chosen to span the main methodological families while including a state-of-the-art representative of each.

### Single-point mutations (Ladder A)

The *zero-shot* category comprises PLM likelihood scorers spanning a range of scales and architectures (ESM-1v [4]; ESM-2 at 650M, 3B and 15B [58]; ESMC-6B [59]), a structure-aware model (SaProt-650M [50]), a retrieval-augmented model (VenusREM [60]), MSA-aware scoring (LFB [61]), a distilled evolutionary proxy (VespaG [62]), and a zero-shot ensemble (the single-mutant proposer of MULTI-evolve [27]). The *supervised few-shot* category trains on a fixed set of labeled variants (*n*=16 and *n*=80) and includes an unaugmented (sequence-only) low-capacity ridge baseline (Hsu OneHot Ridge [63]), a Gaussian-process model with a structure-aware kernel (Kermut [33]), and a parameter-efficient few-shot fine-tuning method (FSFP [34]). The *active learning* category starts from 16 randomly drawn variants and acquires a further 64 over four rounds of 16 (80 total), and comprises EVOLVEpro [6] and our ranking variant EvolveRank. We additionally evaluate Kermut within the same active-learning loop. In active learning, Kermut selects each batch of *b* unmeasured variants (*b* = 16, or *b* = 96 at 480 measurements) greedily by posterior mean (without upper confidence bound (UCB) or expected improvement), and on Ladder A and Ladder B it uses its default ESM-2 650M zero-shot GP mean (whereas on Lattice we compare Kermut both with and without the zero-shot prior). Full descriptions and per-method rationale are given in table D.1.

### Higher-order construction (Ladder B)

Every method is trained on the single and double mutants included in the sampled split and must rank its held-out variants of order ≥ 3. We compare an *additive regression* baseline that predicts each variant from independent per-site effects fitted on the training mutants, the multi-mutant engineering framework MULTI-evolve, the structure-aware Gaussian-process model Kermut (ESM-2 650M), EVOLVEpro, and our ranking variant EvolveRank (both on ESM-2 15B embeddings), together with a minimum-rank ensemble of Kermut and EvolveRank.

### Site-saturated libraries (Lattice)

Adaptive methods operate in closed loop, starting from 16 randomly drawn variants and acquiring a further 64 over four rounds of 16. Alongside a *random* acquisition baseline and a static *zero-shot* scorer (ESM-2 650M), we evaluate two reward- and preference-based generative fine-tuning methods adapted for directed evolution (ERA [39] and DPO [40], following Ibarraran et al. [14]), an active-learning directed-evolution framework (ALDE, using Bayesian-optimization GP-UCB and boosting + greedy [12]), Kermut, EVOLVEpro, and our ranking variant EvolveRank across several embeddings (ESM-2 650M and 15B, SaProt-650M, ESMC-6B). To probe the effect of the zero-shot signal, we additionally run Kermut with the ESM-2 650M zero-shot scores as its GP mean and EvolveRank warm-started from the zero-shot top-16 batch. Finally, we report minimum-rank ensembles that merge two of these rankings.

**Table D.1.** Methods evaluated on Ladder A. Grouped by methodology regime, with rationale for inclusion.

| **Method** | **Category** | **Rationale for inclusion** |
|---|---|---|
| *Zero-shot (no labeled variants)* |  |  |
| ESM-1v [4] | Zero-shot PLM | Early widely used PLM baseline; reference point for newer ESM-2 models. |
| ESM-2 (650M, 3B, 15B) [58] | Zero-shot PLM | The ESM-2 family evaluated at three scales, tracing the scale-vs-performance curve; the 15B model is also the frozen embedding backbone used by EVOLVEpro and EvolveRank. |
| ESMC-6B [59] | Zero-shot PLM | Latest-generation ESM Cambrian model at its largest open (6B) scale; tests whether the newer architecture and training recipe improve zero-shot fitness prediction over the ESM-2 family. |
| SaProt-650M [50] | Structure-aware PLM | Sequence PLM augmented with Foldseek structural tokens; strongest zero-shot scorer in our Ladder A benchmark and included as a state-of-the-art structure-aware representa-tive. Also used (along with the larger SaProt-1.3B model) as a frozen embedding backbone for EvolveRank. |
| VenusREM [60] | Retrieval-augmented PLM | Among the top-performing retrieval-enhanced methods on ProteinGym benchmarks; included as a state-of-the-art representative of this family. |
| VespaG [62] | Distilled evolutionary proxy | Trained on millions of variants annotated using unsuper-vised GEMME-derived scores (no experimental labels); tests whether a small distilled model can rival expensive direct PLM scoring. |
| Likelihood-Fitness Bridg-ing (LFB) [61] | MSA-aware post-hoc scoring | Averages single-sequence PLM log-likelihood ratios across homologous MSA backgrounds without retraining (applied here at two scales, ESM-2 650M and ESM-2 15B); tests the value of explicit evolutionary information on top of a PLM. |
| MULTI-evolve (zero-shot proposer) [27] | Zero-shot ensemble | Combines several zero-shot PLM and structural signals; the initial single-mutant nomination stage of the MULTI-evolve pipeline, included as an ensemble zero-shot baseline on single-mutant DMS data. |
| *Passive supervised (n*=16*, n*=80 *labels)* |  |  |
| Hsu OneHot Ridge [63] | Passive supervised baseline | Unaugmented (sequence-only) one-hot ridge baseline from Hsu et al.; isolates the marginal benefit of active learning at matched budgets. |
| Kermut [33] | Supervised GP | Gaussian-process regressor with a structure-aware muta-tion kernel; a state-of-the-art method on the ProteinGym supervised substitution benchmark. Included as a strong supervised baseline at matched *n*=16 and *n*=80 budgets. |
| Few-Shot Fitness Predic-tion (FSFP) [34] | Few-shot fine-tuning | Recent few-shot fitness predictor with parameter-efficient fine-tuning (LoRA + meta-learning); tested at the same budgets as Hsu and EVOLVEpro for direct comparison. |
| *Active learning (5 rounds, n*=80 *labels in total)* |  |  |
| EVOLVEpro [6] | Active-learning method | Closest prior active-learning method; 5 rounds of acqui-sition over ESM-2 15B embeddings with Random Forest regression; quantifies lift of active learning over passive supervised baselines. |
| EvolveRank (Ours) | Active-learning method | Proposed method: ranks candidates by pairwise compari-son rather than fitness regression, using a random forest preference classifier over frozen PLM embeddings with Bradley–Terry aggregation. |

### D.1 Minimum-rank ensembles

For the minimum-rank ensembles evaluated on Ladder B and Lattice, each candidate is assigned its better rank across the two models. On Ladder B, the models rank the same held-out higher-order variants, and the merged ranking determines the final 16 nominations.

On Lattice, the merged ranking is used in every acquisition round and for the final nominations. Both models are refitted on the same measured set. Already-measured variants are removed from each ranking, and the remaining candidates are re-ranked starting from 0 before merging. The highest-ranked candidates form the next acquisition batch, whose size is specified by the experimental configuration and whose measurements are added to both models’ training data. The ensemble therefore shares one acquisition trajectory and a single total measurement budget. The final 16 nominations are selected using the minimum-rank merge, but this time taken over the full pool, including previously measured variants.

## E Extended results

### E.1 Ladder A

Figure E.1 breaks the Ladder A results down by the property each assay measures, showing that the active *>* supervised *>* zero-shot ordering holds within each of the six categories rather than only in the aggregate.

**Fig. E.1.**
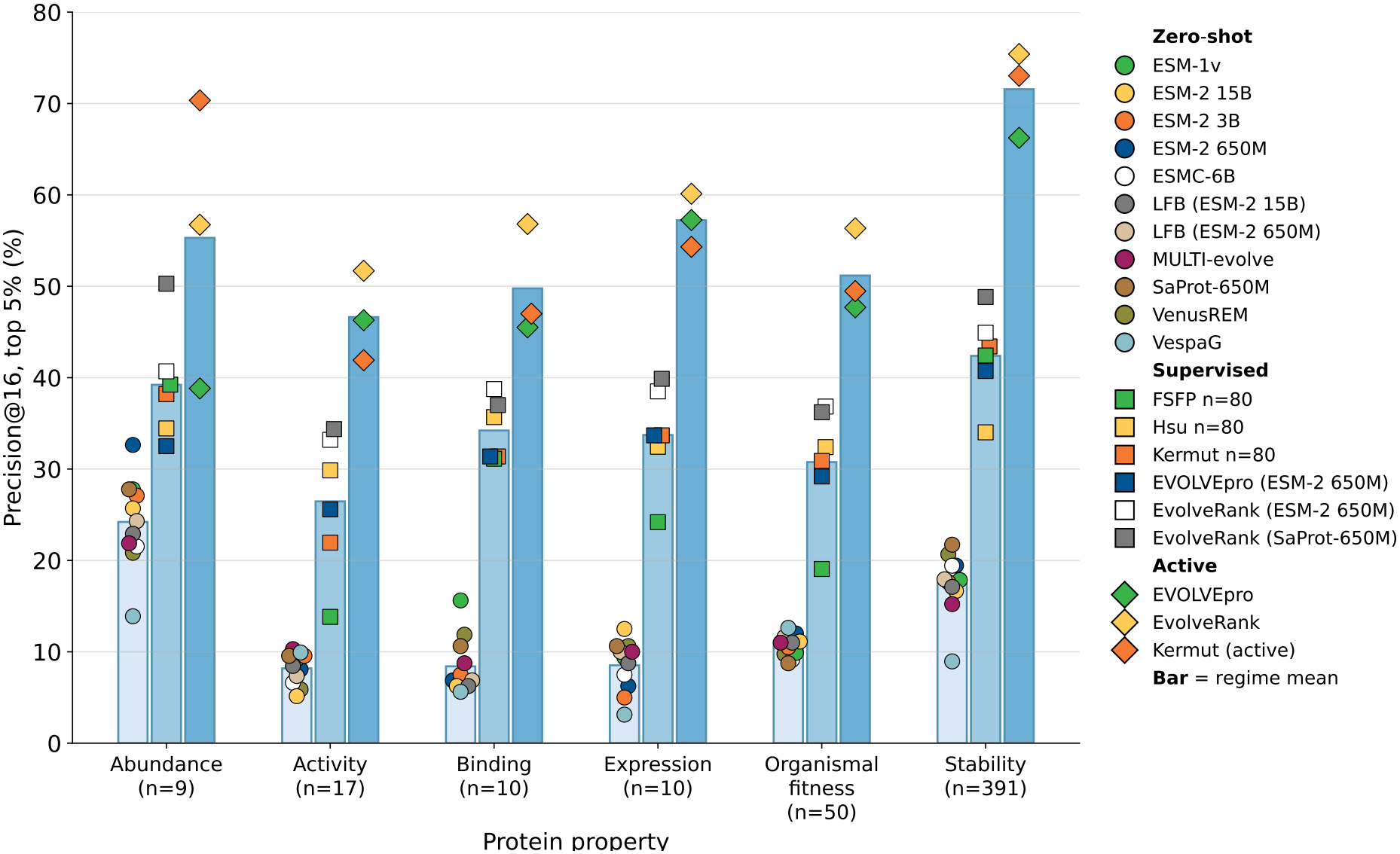
Precision@16 by protein property on the beneficial single-point mutation identification task. Percentage of the 16 nominated variants falling in the true top 5% of fitness, across six property categories of the 487-dataset benchmark (*n* = datasets per category). Bars are the mean over the methods of each regime (Zero-shot, Supervised, Active; shades of blue); points are individual methods (color = method; marker = regime; ESM-2 15B backbone shown for active EVOLVEpro and EvolveRank), each a mean over the category’s datasets. On average, active-learning methods outperform supervised and zero-shot methods across all six property categories.

We ablate the two levers of the active-learning loop—which variants are acquired (random vs. active selection) and which model ranks the library (EvolveRank’s pairwise ranker vs. Kermut’s Gaussian process)—under a fixed budget of 80 measurements, with every method re-ranking the entire library at the final round (table E.1). Pairwise comparisons use two-sided Wilcoxon signed-rank tests across the 487 datasets (per-dataset scores averaged over 10 seeds), with Bonferroni correction over 20 comparisons: five metrics for each of four pairs (Kermut (active learning) versus Kermut (random set); Kermut (EvolveRank-picks set) versus Kermut (random set); EvolveRank (active learning) versus Kermut (active learning); and EvolveRank (active learning) versus Kermut (EvolveRank-picks set)). Acquisition is the dominant factor: for the GP model, random selection is markedly worse than informative picks on every metric (adjusted *p <* 10^−13^). Comparing the two active campaigns, EvolveRank (active learning) surpasses Kermut (active learning) on Precision@16 at the 10% and 5% thresholds (+4.5 and +3.0 percentage points, adjusted *p* = 1.1 × 10^−17^ and 1.5 × 10^−5^, respectively). Notably, this advantage is confined to broad enrichment—on the strictest metrics (Precision@16 at 1%, Recall@16, and FoundTop1) the two differ by at most 0.6 percentage points and are not statistically significantly different after correction, consistent with our broader finding that no single method dominates across regimes. Comparing rankings on the same EvolveRank-selected measurements (EvolveRank (active learning) versus Kermut (EvolveRank-picks set)), EvolveRank (active learning) achieves substantially higher top-10% (+18.6 percentage points, *p*_adj_ = 3.1 × 10^−79^) and top-5% (+11.7 percentage points, *p*_adj_ = 9.6 × 10^−67^) precision, whereas Kermut (EvolveRank-picks set) holds a modest but statistically significant advantage in top-1% precision (+0.5 percentage points, *p*_adj_ = 0.038) and FoundTop1 (+1.8 percentage points, *p*_adj_ = 5.8 × 10^−5^).

**Table E.1.** Active-learning ablation on the single-point benchmark (*n*=487). Each model (EvolveRank’s pairwise ranker on ESM-2 15B embeddings and Kermut’s GP) is fitted on either 80 randomly selected variants or an actively acquired set of 80 variants. In the Kermut (EvolveRank-picks set) arm, the GP is trained on EvolveRank’s measured set. All arms re-rank the full pool after 80 measurements. Values are means across 487 datasets over 10 seeds, 95% bootstrap CIs (1,000 resamples) in brackets. Best per column in bold (random baselines excluded). Statistical comparisons and the multiple-testing correction are described in the accompanying text.

| **Method** | **Precision@16 ↑** |  |  | **Recall@16 ↑** | **FoundTop1 ↑** |
|  | **top 10%** | **top 5%** | **top 1%** |  |  |
|---|---|---|---|---|---|
| Kermut (random set) | 56.6 [54.9, 58.4] | 40.8 [39.2, 42.4] | 12.7 [11.9, 13.5] | 16.5 [15.4, 17.6] | 18.7 [16.8, 20.8] |
| Kermut (EvolveRank-picks set) | 72.4 [70.7, 74.0] | 59.9 [57.9, 61.8] | **22.0 [20.8, 23.3]** | **28.7 [27.0, 30.5]** | **30.3 [27.5, 33.4]** |
| Kermut (active learning) | 86.5 [85.0, 87.8] | 68.6 [66.4, 70.5] | 20.9 [19.6, 22.3] | 27.8 [26.0, 29.8] | 27.9 [25.1, 31.0] |
| EvolveRank (random set) | 69.6 [68.6, 70.5] | 43.1 [42.1, 44.1] | 10.9 [10.4, 11.5] | 14.2 [13.4, 15.0] | 15.4 [13.7, 17.1] |
| EvolveRank (active learning) | **91.0 [90.0, 91.8]** | **71.6 [69.8, 73.2]** | 21.5 [20.3, 22.6] | 28.2 [26.5, 29.9] | 28.5 [25.7, 31.4] |

#### Previously measured nominations

Under the 80-measurement budget, the mean fraction of final top-16 nominations already measured during the campaign is 96.4% for EVOLVEpro, 94.5% for Kermut, and 94.0%, 93.2%, 94.0%, and 94.1% for EvolveRank with ESM-2 15B, ESM-2 650M, SaProt-650M, and SaProt-1.3B, respectively. These fractions are averaged over simulations within each dataset and then across datasets.

#### E.1.1 Comparison with scalar ranking methods

We compare EvolveRank with XGBoost using rank:pairwise and a learning rate of 0.3, and RankReg from REAP [36] with *α* = 0.8 and *α* = 1.0. Both baselines learn scalar ranking scores; RankReg with *α* = 0.8 additionally includes a direct fitness regression term. EvolveRank instead processes two variant embeddings jointly to predict their relative order. All methods use identical frozen ESM-2 650M embeddings and the same randomly selected sets of 80, 160, or 240 measured variants on 487 Ladder A datasets, with 10 seeds per dataset and no adaptive acquisition. Each method performs one fitting and ranking round and nominates 16 variants from the same candidate pool, including training variants. EvolveRank and XGBoost fit on all measured variants; RankReg reserves 20% for early stopping.

EvolveRank achieves the highest mean performance on all five metrics at every tested budget (table E.2). Statistical comparisons use two-sided paired permutation tests on dataset-level means (99,999 permutations), with Holm correction across 45 comparisons: three baseline configurations, five metrics, and three budgets. All adjusted *p*-values are below 0.001 except for top-10% precision against XGBoost at 240 measurements (*p* = 0.009) and 160 measurements (*p* = 0.093). Thus, the difference at 160 measurements is not statistically significant after correction.

#### E.1.2 Component ablations of EvolveRank

We evaluate pair construction, inference orientation, comparison scheduling, aggregation, vote weighting, treatment of uncertain comparisons, and the pairwise classifier. The experiments use the 12 DMS datasets used to benchmark EVOLVEpro, with ESM-2 15B embeddings and 10 simulations per dataset. All configurations start from the same randomly selected variants. We evaluate the final top-16 nominations after 80 measured variants, with WT supplied as an additional reference. Later acquisitions may differ between configurations, so these experiments evaluate each change over the full active-learning campaign.

The default configuration trains a random forest on concatenated embeddings, using one randomly selected orientation of each unordered training pair. At inference, both orientations are evaluated, and the direction with the higher predicted probability determines the winner. Swiss scheduling selects the comparisons, and Bradley–Terry aggregates their outcomes, with equal weight assigned to each win.

##### Training-pair construction

*Train on both pair orientations* includes both (*A, B*) and (*B, A*), with opposite labels, doubling the training examples. *Difference features, both orientations* also includes both orientations but represents each pair by the embedding difference *e_A_* − *e_B_*, rather than the concatenation [*e_A_, e_B_*]. Comparing these two configurations tests the representation change while retaining both training orientations.

**Table E.2.** Controlled comparison with scalar ranking methods on Ladder A. Results are averaged first over 10 seeds within each dataset and then across 487 datasets. All values are percentages; higher is better. Bold indicates the highest mean within each budget and metric. All methods use frozen ESM-2 650M embeddings and the same measured sets, without adaptive acquisition.

| **Method** | **Precision@16** ↑ |  |  | **Recall@16** ↑ | **FoundTop1** ↑ |
|  | **top 10%** | **top 5%** | **top 1%** |  |  |
|---|---|---|---|---|---|
| *80 measured variants* |  |  |  |  |  |
| RankReg, *α* = 1.0 | 23.41 | 14.29 | 4.10 | 5.49 | 6.49 |
| RankReg, *α* = 0.8 | 30.03 | 19.61 | 6.05 | 8.07 | 10.43 |
| XGBoost | 64.57 | 36.50 | 8.34 | 10.93 | 11.70 |
| EvolveRank | **68.23** | **43.34** | **11.13** | **14.42** | **16.84** |
| *160 measured variants* |  |  |  |  |  |
| RankReg, *α* = 1.0 | 29.71 | 18.90 | 5.57 | 7.52 | 9.49 |
| RankReg, *α* = 0.8 | 40.66 | 28.93 | 9.81 | 13.14 | 17.35 |
| XGBoost | 87.96 | 58.12 | 13.06 | 16.96 | 18.48 |
| EvolveRank | **88.33** | **63.06** | **16.09** | **20.65** | **23.61** |
| *240 measured variants* |  |  |  |  |  |
| RankReg, *α* = 1.0 | 34.41 | 22.22 | 6.78 | 9.12 | 11.81 |
| RankReg, *α* = 0.8 | 47.38 | 35.06 | 12.85 | 17.09 | 22.53 |
| XGBoost | 94.63 | 77.55 | 17.81 | 23.09 | 24.66 |
| EvolveRank | **95.14** | **79.43** | **20.65** | **26.47** | **29.65** |

##### Inference orientation

*Single-direction comparison* evaluates one randomly selected orientation of each match. The first variant wins if its predicted probability exceeds 0.5; otherwise, the second wins.

##### Comparison scheduling

*Round-robin instead of Swiss* compares every candidate with every other candidate. This tests whether exhaustive comparisons improve performance over the subset selected by Swiss scheduling. Note that the tested round-robin configuration uses a dense Bradley–Terry solver with Laplace smoothing (smoothing=1e-4), whereas Swiss scheduling uses the sparse unsmoothed Bradley–Terry solver.

##### Aggregation and vote weighting

*Raw win counts instead of Bradley–Terry* ranks candidates by their number of predicted wins. *Margin-weighted votes* retains Bradley–Terry but weights each win by |*p*(*A > B*) − *p*(*B > A*)|, giving more weight to clearer preferences. These weights affect aggregation only; Swiss pairings still use one point per win.

##### Uncertain comparisons

*Confidence-based ties + Bradley–Terry* declares a winner only when one direction has a higher predicted probability than the other and that probability exceeds 0.6. Otherwise, the match is a tie. Ties contribute half a point to each candidate for Swiss pairing, while Bradley–Terry uses only decisive outcomes. *Confidence-based ties + Davidson* retains the same tie rule but uses Davidson aggregation to incorporate ties when estimating candidate strengths.

##### Pairwise classifier

We replace the random forest with histogram gradient boosting, L2-regularized logistic regression, or an MLP. The tested MLP has one hidden layer of 128 units and uses L2 regularization and early stopping.

##### Interpretation

Bradley–Terry aggregation achieves higher means than raw win counts on all five metrics (table E.3), including top-10% Precision@16 (83.18% versus 70.73%) and Recall@16 (8.18% versus 6.04%). With both training orientations included, concatenation outperforms difference features on all metrics except FoundTop1, which is equal: top-10% precision is 82.14% versus 66.35%. Training on both orientations does not improve any reported mean over the default.

The random forest outperforms logistic regression and the tested MLP on all five metrics. Histogram gradient boosting achieves slightly higher top-10% precision (84.22% versus 83.18%) but lower values on the other four metrics. Swiss scheduling achieves higher values on all five reported mean metrics than the tested round-robin configuration, while requiring fewer pairwise comparisons. Evaluating both inference orientations yields higher top-1% precision, top-10% precision, and Recall@16 than evaluating a single orientation, with slightly lower top-5% precision and unchanged FoundTop1.

Other modifications improve particular metrics: margin weighting increases top-1% precision, confidence-based ties with Bradley–Terry increase top-5% precision and FoundTop1, and Davidson aggregation achieves the highest FoundTop1. These gains come with lower values on other metrics. The default achieves the highest mean Recall@16 and the strongest balance across objectives.

**Table E.3.** Component ablations of EvolveRank. Results evaluate the top-16 nominations after 80 measurements, with WT supplied as an additional reference. Values are percentages, averaged first over 10 simulations within each dataset and then across the 12 datasets. Higher is better; bold indicates the highest mean in each column. The default configuration is the reference.

| **Configuration** | **Precision@16** ↑ |  |  | **Recall@16** ↑ | **FoundTop1** ↑ |
|  | **top 10%** | **top 5%** | **top 1%** |  |  |
|---|---|---|---|---|---|
| EvolveRank—default | 83.18 | 61.04 | 19.01 | **8.18** | 4.17 |
| *Training pair construction* |  |  |  |  |  |
| Train on both pair orientations | 82.14 | 58.80 | 18.65 | 7.55 | 0.83 |
| Difference features, both orientations | 66.35 | 49.32 | 15.42 | 6.72 | 0.83 |
| *Inference orientation* |  |  |  |  |  |
| Single-direction comparison | 82.50 | 61.25 | 18.07 | 7.14 | 4.17 |
| *Comparison schedule* |  |  |  |  |  |
| Round-robin instead of Swiss | 82.71 | 59.32 | 16.15 | 6.77 | 0.00 |
| *Rank aggregation* |  |  |  |  |  |
| Raw win counts instead of Bradley–Terry | 70.73 | 51.88 | 14.27 | 6.04 | 3.33 |
| Margin-weighted votes | 81.93 | 58.18 | **19.74** | 7.71 | 3.33 |
| Confidence-based ties + Bradley–Terry | 82.92 | **61.98** | 18.54 | 7.71 | 5.00 |
| Confidence-based ties + Davidson | 82.19 | 57.55 | 17.19 | 7.76 | **5.83** |
| *Preference classifier* |  |  |  |  |  |
| Histogram gradient boosting instead of RF | **84.22** | 60.31 | 16.67 | 7.66 | 3.33 |
| Logistic regression instead of RF | 50.42 | 32.34 | 8.96 | 3.65 | 0.00 |
| MLP instead of RF | 31.56 | 18.54 | 4.27 | 1.35 | 0.83 |

### E.2 Ladder B

table E.4 repeats the Ladder B comparison with each protein family contributing once rather than each landscape, and table E.5 varies the EvolveRank backbone; relative method rankings depend on weighting, backbone, and metric.

### E.3 Lattice

The full Lattice comparison is reported in the main text (Table 4); here we report the fraction of previously measured nominations and additional comparisons against MLDE and ALDE.

#### Previously measured nominations

Under the 80-measurement budget, the mean fraction of final top-16 nominations already measured during the campaign is 82.4% for EVOLVEpro, 76.7% for EvolveRank with ESM-2 15B, 80.7% for Kermut, 99.1% for ALDE (GP-UCB), and 77.3% for the Kermut–EvolveRank ensemble with ESM-2 15B. These fractions are averaged over simulations, then over landscapes within each family, and finally across the six equally weighted protein families.

#### E.3.1 Comparison with MLDE and ALDE at 80 measurements

Each method has access to 80 fitness labels. MLDE uses 80 randomly selected variants, while ALDE (boosting + greedy) and EvolveRank start from the same 16 variants and acquire another 64 adaptively over four batches of 16. MLDE uses one-hot representations and averages predictions from five XGBoost models trained on different 90/10 training–validation splits of the same 80 measurements, without adaptive acquisition. Final top-16 shortlists are ranked over the full eligible candidate pool, including training variants, and evaluated retrospectively using known experimental fitness values. Results are averaged over ten campaigns per landscape, then across landscapes within each protein family, with equal weight assigned to the six families.

Both EvolveRank configurations achieve higher mean values than MLDE and ALDE (boosting + greedy) on all five metrics (table E.6). Among these four configurations, EvolveRank with SaProt-650M achieves the highest mean on four metrics, while EvolveRank with ESM-2 15B achieves the highest mean Recall@16.

**Table E.4.** Ladder B: results averaged over protein families rather than individual datasets. Each protein family contributes once (the 31 protein families; the correlated TrpB libraries are pooled into a single family), which prevents any one heavily sampled family from dominating. Values are means over protein families with 95% bootstrap CIs; the median split of Table 3 is applied to each family’s mean epistasis. Ensembles merge their two constituent rankings by minimum rank. The relative ordering depends on the metric and backbone. Boldface marks the best point estimate per column within each block.

| **Method** | **N** | **Precision@16 ↑** |  |  | **Recall@16 ↑** | **FoundTop1 ↑** |
|  |  | **top 10%** | **top 5%** | **top 1%** |  |  |
|---|---|---|---|---|---|---|
| *All protein families (reciprocal-sign epistasis 0.00–0.31)* |  |  |  |  |  |  |
| Additive regression | 31 | 43.0 [36.7, 49.3] | 27.1 [22.5, 31.6] | 8.9 [7.3, 10.7] | 43.9 [36.8, 50.7] | 63.7 [52.7, 74.0] |
| MULTI-evolve | 31 | 42.7 [36.4, 49.4] | 26.6 [22.1, 31.4] | 8.7 [7.1, 10.6] | 43.8 [36.6, 50.9] | 64.9 [54.3, 75.4] |
| Kermut | 31 | 45.1 [38.4, 51.6] | 28.3 [23.6, 33.2] | **9.2 [7.5, 11.1]** | 45.9 [38.6, 53.0] | **65.8 [55.6, 76.1]** |
| EVOLVEpro (ESM-2 15B) | 31 | 39.1 [33.7, 45.2] | 24.3 [20.3, 28.7] | 7.7 [6.0, 9.5] | 38.8 [32.8, 44.9] | 57.0 [47.5, 66.5] |
| EvolveRank (ESM-2 650M) | 31 | 41.1 [35.5, 46.9] | 25.5 [21.3, 29.9] | 7.9 [6.3, 9.8] | 41.2 [34.9, 47.1] | 58.3 [47.3, 68.5] |
| EvolveRank (ESM-2 15B) | 31 | 42.4 [36.5, 48.8] | 26.2 [21.9, 31.1] | 8.3 [6.6, 10.3] | 42.7 [36.0, 49.6] | 59.6 [49.0, 70.1] |
| EvolveRank (SaProt-650M) | 31 | 42.8 [36.7, 49.2] | 26.7 [22.2, 31.5] | 8.6 [6.9, 10.3] | 42.5 [36.1, 48.8] | 61.5 [50.4, 71.7] |
| EvolveRank (SaProt-1.3B) | 31 | 41.0 [35.0, 47.6] | 25.7 [21.2, 31.0] | 8.3 [6.6, 10.1] | 41.8 [35.3, 47.7] | 60.0 [48.5, 70.2] |
| EvolveRank (ESMC-6B) | 31 | 39.7 [34.2, 45.8] | 24.7 [20.4, 29.6] | 8.2 [6.6, 10.0] | 40.4 [33.8, 46.8] | 59.3 [48.5, 69.9] |
| EVOLVEpro (ESM-2 15B) + EvolveRank (ESM-2 15B) | 31 | 41.8 [36.1, 48.2] | 26.0 [21.8, 30.8] | 8.4 [6.8, 10.3] | 42.0 [35.7, 48.4] | 60.6 [50.3, 71.3] |
| Kermut + EvolveRank (ESM-2 15B) | 31 | **45.2 [38.8, 51.7]** | **28.5 [24.1, 33.2]** | 9.2 [7.5, 11.0] | **46.1 [39.0, 53.1]** | 64.9 [54.6, 74.8] |
| *More additive families (reciprocal-sign epistasis 0.00–0.19)* |  |  |  |  |  |  |
| Additive regression | 19 | 50.5 [43.7, 57.7] | 31.7 [26.7, 37.1] | 10.0 [8.2, 12.0] | 51.1 [42.8, 58.8] | 68.9 [57.9, 79.0] |
| MULTI-evolve | 19 | 49.9 [43.6, 57.3] | 31.2 [26.2, 36.9] | 9.8 [8.0, 12.3] | 50.7 [41.8, 59.1] | 69.5 [57.4, 80.0] |
| Kermut | 19 | **51.7 [44.8, 59.5]** | **32.5 [26.9, 38.8]** | **10.2 [8.3, 12.4]** | **53.2 [44.3, 61.5]** | **70.5 [58.9, 80.5]** |
| EVOLVEpro (ESM-2 15B) | 19 | 42.9 [36.2, 49.9] | 26.6 [21.7, 32.1] | 8.0 [6.0, 10.4] | 42.8 [35.0, 50.5] | 57.6 [48.2, 67.1] |
| EvolveRank (ESM-2 650M) | 19 | 45.8 [39.0, 52.7] | 28.0 [22.9, 33.7] | 8.2 [6.1, 10.7] | 45.7 [37.7, 53.6] | 59.5 [46.3, 72.6] |
| EvolveRank (ESM-2 15B) | 19 | 47.4 [40.6, 55.1] | 29.2 [24.1, 35.1] | 8.7 [6.6, 11.3] | 47.3 [38.6, 55.8] | 60.3 [47.9, 71.6] |
| EvolveRank (SaProt-650M) | 19 | 47.3 [40.5, 54.7] | 29.3 [24.5, 34.8] | 9.0 [7.4, 11.0] | 47.2 [38.3, 55.4] | 64.5 [50.5, 77.4] |
| EvolveRank (SaProt-1.3B) | 19 | 45.9 [39.4, 53.0] | 28.5 [23.5, 34.0] | 8.5 [6.8, 10.3] | 46.1 [37.7, 54.2] | 62.9 [49.5, 76.3] |
| EvolveRank (ESMC-6B) | 19 | 43.6 [36.9, 51.0] | 27.1 [22.3, 32.6] | 8.4 [6.8, 10.3] | 44.5 [36.1, 53.0] | 60.5 [46.3, 73.7] |
| EVOLVEpro (ESM-2 15B) + EvolveRank (ESM-2 15B) | 19 | 46.2 [39.7, 53.6] | 28.7 [23.8, 34.2] | 8.9 [6.9, 11.3] | 46.3 [38.2, 54.5] | 63.4 [52.4, 74.2] |
| Kermut + EvolveRank (ESM-2 15B) | 19 | 51.6 [45.0, 58.6] | 32.5 [27.7, 37.6] | 10.0 [8.2, 12.1] | 52.8 [44.2, 60.8] | 69.5 [57.9, 80.0] |
| *More epistatic families (reciprocal-sign epistasis 0.20–0.31)* |  |  |  |  |  |  |
| Additive regression | 12 | 31.2 [24.9, 38.4] | 19.7 [14.9, 25.8] | 7.2 [4.8, 10.2] | 32.6 [24.9, 41.5] | 55.4 [35.8, 76.2] |
| MULTI-evolve | 12 | 31.2 [25.1, 38.1] | 19.3 [14.6, 25.2] | 7.0 [4.7, 9.7] | 32.9 [24.8, 42.2] | 57.6 [37.6, 79.2] |
| Kermut | 12 | 34.5 [27.7, 41.9] | 21.5 [16.8, 27.2] | 7.6 [5.2, 10.6] | 34.4 [27.2, 42.9] | 58.3 [40.0, 77.9] |
| EVOLVEpro (ESM-2 15B) | 12 | 33.2 [26.9, 40.3] | 20.5 [15.8, 26.1] | 7.2 [4.9, 10.0] | 32.6 [25.5, 40.3] | 55.9 [38.3, 73.5] |
| EvolveRank (ESM-2 650M) | 12 | 33.8 [28.4, 39.5] | 21.6 [17.0, 26.7] | 7.5 [5.1, 10.0] | 33.9 [27.0, 41.0] | 56.5 [39.5, 73.8] |
| EvolveRank (ESM-2 15B) | 12 | 34.4 [27.7, 42.4] | 21.4 [16.2, 28.2] | 7.7 [5.2, 10.8] | 35.4 [27.2, 44.0] | **58.7 [40.3, 76.7]** |
| EvolveRank (SaProt-650M) | 12 | **35.7 [28.0, 44.4]** | **22.5 [16.7, 29.7]** | 7.8 [5.2, 11.2] | 35.2 [28.1, 42.4] | 56.8 [40.2, 74.3] |
| EvolveRank (SaProt-1.3B) | 12 | 33.3 [25.0, 42.8] | 21.4 [14.5, 29.7] | **8.0 [5.1, 11.3]** | 34.9 [27.6, 43.2] | 55.5 [38.8, 73.0] |
| EvolveRank (ESMC-6B) | 12 | 33.5 [26.5, 41.8] | 20.9 [14.9, 28.4] | 7.8 [5.2, 11.2] | 33.8 [26.2, 42.5] | 57.4 [42.0, 75.3] |
| EVOLVEpro (ESM-2 15B) + EvolveRank (ESM-2 15B) | 12 | 34.9 [28.1, 42.9] | 21.7 [16.4, 28.3] | 7.7 [5.2, 10.9] | 35.3 [27.3, 43.8] | 56.2 [37.9, 75.0] |
| Kermut + EvolveRank (ESM-2 15B) | 12 | 35.0 [28.0, 43.1] | 22.3 [17.0, 29.2] | 7.8 [5.3, 10.9] | **35.5 [27.6, 44.6]** | 57.8 [40.0, 76.5] |

#### E.3.2 Evaluation under the original SSMuLA protocol

To complement the Lattice comparison with an established external reference, we evaluate EvolveRank with SaProt-650M under the original SSMuLA protocol and metrics [11]. We use SSMuLA’s 12 main landscapes, the released scale2max fitness labels, and experimentally measured variant pools, excluding stop-codon variants and retaining WT. EvolveRank starts from the same 120 random initial observations reconstructed for standard ALDE ×4 from the authors’ released seeds and sampling procedure, including repeated samples. It then acquires three adaptive batches of 120, for a total of 480 measurement slots. We run 50 campaigns per landscape and average results equally across the 12 landscapes.

We follow the evaluation conventions used by the SSMuLA authors: MLDE is evaluated by the maximum fitness within its predicted top-96 shortlist, whereas ALDE is evaluated by the maximum fitness over all variants measured during the campaign. We evaluate EvolveRank using the same convention as their ALDE implementation. A cumulative rescoring of MLDE, using training sets reconstructed under the authors’ default seed settings, changes its average maximum fitness only to 0.8298 and leaves its global-optimum fraction unchanged.

EvolveRank achieves higher aggregate values than standard MLDE and ALDE ×4 on both metrics (table E.7). Its advantage varies across landscapes: it exceeds ALDE ×4 in average maximum fitness on seven of the twelve landscapes.

**Table E.5.** Ladder B: additional embedding backbones and ensembles, averaged over datasets. Extended version of Table 3 with EvolveRank run on five embedding backbones and two minimum-rank ensembles. Values are per-dataset means over 10 replicate splits with 95% bootstrap CIs; landscapes are split at the median fraction of reciprocal-sign epistatic motifs. Boldface marks the best point estimate per column within each block.

| **Method** | **N** | **Precision@16 ↑** |  |  | **Recall@16 ↑** | **FoundTop1 ↑** |
|  |  | **top 10%** | **top 5%** | **top 1%** |  |  |
|---|---|---|---|---|---|---|
| *All landscapes (reciprocal-sign epistasis 0.00–0.34)* |  |  |  |  |  |  |
| Additive regression | 44 | 40.0 [34.3, 46.5] | 25.3 [21.2, 30.1] | 8.0 [6.6, 9.6] | 41.2 [35.3, 47.3] | 58.0 [48.6, 68.4] |
| MULTI-evolve | 44 | 39.9 [34.1, 46.5] | 24.9 [20.8, 29.9] | 7.9 [6.4, 9.7] | 41.2 [35.3, 47.4] | 58.9 [49.3, 68.9] |
| Kermut | 44 | 41.3 [34.8, 48.4] | 26.0 [21.4, 31.0] | 8.2 [6.7, 9.9] | 42.1 [35.8, 48.4] | 59.1 [50.5, 68.6] |
| EVOLVEpro (ESM-2 15B) | 44 | 37.2 [31.8, 43.6] | 23.3 [19.6, 27.9] | 7.2 [5.8, 8.9] | 37.3 [32.1, 42.6] | 54.3 [45.7, 63.6] |
| EvolveRank (ESM-2 650M) | 44 | 38.6 [33.2, 44.8] | 24.2 [20.0, 29.0] | 7.4 [6.0, 9.1] | 38.8 [33.7, 44.3] | 55.2 [46.4, 64.6] |
| EvolveRank (ESM-2 15B) | 44 | 39.8 [34.5, 46.2] | 24.8 [20.9, 29.6] | 7.7 [6.3, 9.5] | 40.5 [35.0, 46.5] | 56.8 [47.9, 66.6] |
| EvolveRank (SaProt-650M) | 44 | 40.0 [34.0, 46.8] | 25.2 [20.8, 30.4] | 8.0 [6.5, 9.8] | 40.3 [35.0, 46.1] | 58.0 [48.9, 67.0] |
| EvolveRank (SaProt-1.3B) | 44 | 38.6 [32.5, 45.2] | 24.5 [19.9, 29.9] | 7.7 [6.1, 9.6] | 39.4 [34.1, 45.3] | 55.2 [45.5, 65.2] |
| EvolveRank (ESMC-6B) | 44 | 37.3 [31.9, 43.2] | 23.4 [19.4, 28.1] | 7.6 [6.2, 9.3] | 38.2 [32.8, 43.7] | 55.9 [46.6, 66.4] |
| EVOLVEpro (ESM-2 15B) + EvolveRank (ESM-2 15B) | 44 | 39.5 [34.0, 45.7] | 24.8 [20.8, 29.6] | 7.8 [6.3, 9.6] | 40.0 [34.6, 45.7] | 56.8 [47.7, 66.6] |
| Kermut + EvolveRank (ESM-2 15B) | 44 | **41.9 [35.8, 48.6]** | **26.6 [22.2, 31.4]** | **8.3 [6.8, 10.0]** | **43.0 [37.1, 49.4]** | **59.5 [50.2, 69.5]** |
| *More additive half (reciprocal-sign epistasis 0.00–0.19)* |  |  |  |  |  |  |
| Additive regression | 22 | 52.4 [45.9, 58.9] | 33.0 [28.4, 38.6] | 10.0 [8.5, 11.9] | 51.8 [44.0, 59.7] | 69.5 [59.1, 80.0] |
| MULTI-evolve | 22 | 51.8 [45.6, 58.9] | 32.2 [27.6, 38.2] | 9.9 [8.2, 12.0] | 51.4 [42.6, 59.9] | 70.0 [58.2, 80.5] |
| Kermut | 22 | **54.2 [47.2, 62.6]** | **34.4 [28.8, 41.1]** | **10.5 [8.7, 12.6]** | **53.7 [45.3, 61.7]** | **70.5 [59.5, 80.0]** |
| EVOLVEpro (ESM-2 15B) | 22 | 45.9 [39.0, 53.4] | 28.6 [23.8, 34.3] | 8.4 [6.6, 10.7] | 44.0 [36.8, 51.3] | 59.5 [49.5, 68.6] |
| EvolveRank (ESM-2 650M) | 22 | 47.8 [41.3, 55.5] | 29.9 [24.7, 36.6] | 8.8 [6.8, 11.2] | 46.4 [39.6, 53.2] | 62.3 [50.0, 74.1] |
| EvolveRank (ESM-2 15B) | 22 | 48.8 [42.2, 56.5] | 30.2 [25.4, 36.2] | 9.0 [7.2, 11.3] | 47.9 [39.9, 56.2] | 61.4 [48.6, 72.7] |
| EvolveRank (SaProt-650M) | 22 | 50.1 [42.8, 58.4] | 31.8 [26.2, 38.8] | 9.9 [8.0, 12.2] | 48.6 [40.9, 56.4] | 68.2 [55.0, 79.6] |
| EvolveRank (SaProt-1.3B) | 22 | 49.2 [42.1, 57.6] | 31.4 [25.3, 38.8] | 9.6 [7.4, 12.3] | 48.0 [39.9, 55.7] | 66.4 [53.2, 78.2] |
| EvolveRank (ESMC-6B) | 22 | 46.2 [39.6, 53.5] | 29.3 [24.4, 35.1] | 9.2 [7.4, 11.4] | 45.9 [38.3, 53.4] | 64.1 [50.9, 76.4] |
| EVOLVEpro (ESM-2 15B) + EvolveRank (ESM-2 15B) | 22 | 48.6 [42.1, 56.1] | 30.5 [25.6, 36.6] | 9.3 [7.6, 11.6] | 47.5 [39.7, 55.3] | 65.0 [54.1, 75.5] |
| Kermut + EvolveRank (ESM-2 15B) | 22 | 53.5 [47.4, 60.9] | 33.9 [29.2, 39.9] | 10.3 [8.6, 12.4] | 53.4 [45.5, 61.5] | 70.0 [59.5, 80.5] |
| *More epistatic half (reciprocal-sign epistasis 0.20–0.34)* |  |  |  |  |  |  |
| Additive regression | 22 | 27.6 [20.9, 34.8] | 17.6 [12.7, 22.9] | 5.9 [4.0, 8.0] | 30.5 [23.8, 37.4] | 46.4 [32.7, 60.0] |
| MULTI-evolve | 22 | 28.0 [21.1, 35.1] | 17.5 [12.6, 22.8] | 5.9 [4.0, 7.9] | 31.1 [24.3, 38.3] | 47.7 [33.6, 61.8] |
| Kermut | 22 | 28.3 [20.8, 36.5] | 17.6 [12.3, 23.1] | 6.0 [4.0, 8.2] | 30.6 [23.1, 37.8] | 47.7 [34.5, 60.9] |
| EVOLVEpro (ESM-2 15B) | 22 | 28.6 [22.0, 35.5] | 18.0 [13.3, 23.0] | 6.0 [4.1, 8.2] | 30.5 [24.2, 36.7] | 49.1 [35.5, 62.7] |
| EvolveRank (ESM-2 650M) | 22 | 29.3 [22.9, 35.8] | 18.4 [13.7, 23.4] | 6.0 [4.2, 8.0] | 31.3 [24.7, 37.6] | 48.2 [35.5, 61.4] |
| EvolveRank (ESM-2 15B) | 22 | **30.8 [23.8, 38.4]** | 19.3 [14.3, 24.6] | **6.4 [4.5, 8.6]** | **33.1 [26.4, 39.7]** | **52.3 [39.1, 65.5]** |
| EvolveRank (SaProt-650M) | 22 | 29.9 [22.3, 38.0] | 18.7 [13.4, 24.4] | 6.1 [4.1, 8.4] | 32.0 [25.1, 38.8] | 47.7 [34.5, 61.4] |
| EvolveRank (SaProt-1.3B) | 22 | 28.0 [20.7, 35.8] | 17.6 [12.3, 23.6] | 5.8 [3.8, 8.2] | 30.9 [23.9, 37.8] | 44.1 [30.0, 58.2] |
| EvolveRank (ESMC-6B) | 22 | 28.4 [21.8, 35.7] | 17.5 [12.5, 22.9] | 6.1 [4.1, 8.4] | 30.5 [24.0, 37.1] | 47.7 [34.5, 61.8] |
| EVOLVEpro (ESM-2 15B) + EvolveRank (ESM-2 15B) | 22 | 30.4 [23.3, 37.8] | 19.0 [14.0, 24.4] | 6.2 [4.2, 8.5] | 32.5 [25.9, 39.1] | 48.6 [34.5, 62.3] |
| Kermut + EvolveRank (ESM-2 15B) | 22 | 30.3 [22.7, 38.5] | **19.3 [14.1, 24.9]** | 6.3 [4.3, 8.6] | 32.6 [25.4, 39.9] | 49.1 [35.9, 62.7] |

**Table E.6.** MLDE, ALDE and EvolveRank under the Lattice protocol at 80 measurements. MLDE uses a fixed random training set; ALDE and EvolveRank acquire measurements adaptively. Values are percentages, averaged over the six equally weighted protein families. Brackets indicate 95% bootstrap confidence intervals from 1,000 resamples of the six families (seed 42). Bold indicates the highest mean among the four configurations in each column.

| **Method** | **Precision@16 ↑** |  |  | **Recall@16 ↑** | **FoundTop1 ↑** |
|  | **top 10%** | **top 5%** | **top 1%** |  |  |
|---|---|---|---|---|---|
| MLDE | 71.8 [49.8, 92.3] | 59.8 [38.8, 80.4] | 26.8 [12.9, 43.9] | 5.5 [0.7, 11.6] | 3.3 [0.0, 10.0] |
| ALDE (boosting + greedy) | 82.7 [64.9, 99.6] | 77.5 [58.8, 95.9] | 56.5 [40.6, 72.1] | 17.6 [5.3, 31.4] | 21.8 [5.2, 38.5] |
| EvolveRank (ESM-2 15B) | 88.9 [80.4, 96.8] | 80.1 [65.5, 93.6] | 67.8 [47.0, 87.6] | **27.5 [10.5, 43.8]** | 23.2 [4.8, 41.5] |
| EvolveRank (SaProt-650M) | **89.7 [78.0, 98.6]** | **82.7 [66.7, 96.2]** | **70.2 [52.7, 87.6]** | 26.4 [7.9, 45.0] | **23.8 [5.5, 43.3]** |

### E.4 Sensitivity to nomination size and measurement budget

This section examines how performance and relative method rankings vary across nomination sizes and measurement budgets. We assess which conclusions from the default evaluation with 16 nominations remain consistent when fewer or more variants are selected. On Ladder A, EvolveRank with SaProt-1.3B has the highest mean across all six metrics and tested nomination sizes at both measurement budgets among the configurations evaluated. On Ladder B, the relative ordering of Kermut and EvolveRank in top-10% precision consistently favors Kermut on more additive landscapes and EvolveRank on more epistatic landscapes across the tested nomination sizes. On Lattice, the leading configuration depends on nomination size and metric. For example, at 480 measurements, EvolveRank with SaProt-650M achieves higher mean top-1% precision than Kermut for 16 nominations (97.0% versus 94.2%), whereas Kermut leads for 96 nominations (77.0% versus 73.2%). This suggests different strengths in selecting a few outstanding variants or a broader set of promising candidates. These results motivate comparing methods under the nomination size, measurement budget, and evaluation criteria relevant to the intended application.

#### Nomination-size sensitivity

We evaluate *k* = 4, 8, 16 at a budget of 80 measurements for Ladder A and Lattice, and on the fixed Ladder B training splits. At 480 measurements, Ladder A and Lattice use *k* = 8, 16, 32, 64, 96. All *k* values within a campaign are prefixes of the same final model ranking. No additional fitting or acquisition is performed. The 80-measurement campaigns use 16 initial observations plus four batches of 16; the 480-measurement campaigns use 96 initial observations plus four batches of 96. Budget and acquisition batch size therefore change jointly between these settings.

**Table E.7.** MLDE, ALDE and EvolveRank under the original SSMuLA evaluation. Values are averaged equally across the 12 main landscapes. MLDE and ALDE values are taken from the authors’ released results; EvolveRank uses 50 campaigns per landscape. Higher is better; bold indicates the highest aggregate value in each column.

| **Method** | **Average maximum fitness** | **Fraction reaching the global optimum** |
|---|---|---|
| MLDE | 0.8297 | 36.3% |
| ALDE (boosting + greedy) ×4 | 0.8665 | 58.8% |
| EvolveRank (SaProt-650M) | **0.8894** | **62.7%** |

Precision@*k* is the fraction of nominations at or above the landscape’s 90th, 95th, or 99th fitness percentile. Recall@*k* is the overlap with the true top-*k* set, divided by *k*. We retain the original tie-ordering conventions for each task and configuration. FoundTop1 follows the existing tables: on Ladder A, a nomination is counted as a hit if its normalized activity is at least 0.9999 (or it attains the exact maximum when normalized labels are unavailable); on Ladder B and Lattice, it must attain the maximum recorded fitness. Ladder A additionally reports UniqPos: the number of distinct mutated positions among nominated top-decile hits. UniqPos is a count; all other values are percentages. Ladder A and Lattice nominations may include previously measured variants. Ladder B nominations and precision thresholds are restricted to the held-out higher-order candidate pool.

We first average ten runs per landscape (one deterministic ranking for zero-shot baselines). Ladder A averages 487 datasets. Ladder B averages 44 landscapes and separately the original fixed 22/22 epistasis strata. Lattice first averages landscapes within protein families and then averages the six families equally. Brackets show 95% percentile bootstrap intervals from 1,000 resamples of the aggregation units, with seed 42 and the original table’s input ordering. Bold marks the highest unrounded mean for each *k* and metric within a table. It does not indicate statistical significance.

#### Coverage

Ladder A includes four learned configurations and two zero-shot baselines at both budgets. Ladder B includes six individual methods and the Kermut–EvolveRank ensemble. Lattice includes eleven configurations at 80 measurements and seven at 480. The method set is fixed across *k* within each task and budget. These are selected complete configurations, not every baseline in the benchmark. Zero-shot methods consume no experimental labels; their repetition across budget tables is for reference. The 80-measurement Lattice ensemble uses EvolveRank with ESM-2 15B. Warm-start EvolveRank uses ESM-2 650M zero-shot top-16 predictions as its initial measurements, replacing the random initial batch. Its results therefore compare initialization strategies as well as predictive methods. Neither this warm-start configuration nor the ensemble is included at 480 measurements.

#### Interpretation

Rankings below describe mean scores. Changes in order do not establish statistically significant reversals. Increasing *k* can lower precision even with unchanged predictions, particularly when the number of true top-percentile variants is smaller than *k*. The reference set for Recall@*k* also grows with *k*, so recall need not increase monotonically. FoundTop1 cannot decrease when expanding a fixed nomination list. UniqPos likewise cannot decrease, but a larger value at a larger *k* does not by itself establish a better method. Ladder B is not extended to *k* = 96: its median held-out pool contains 125 variants, so 96 nominations would cover about 77% of a median-sized pool.

#### E.4.1 Ladder A: 80 measurements

Among the six configurations evaluated, EvolveRank with SaProt-1.3B has the highest mean on all six metrics at *k* = 4, 8, 16. This includes UniqPos. The complete ordering remains unchanged for top-1% precision, Recall@*k*, and FoundTop1, but changes for top-10% precision, top-5% precision, and UniqPos. For example, EVOLVEpro exceeds adaptive Kermut in top-10% precision at *k* = 8 (95.4% versus 92.5%), whereas Kermut exceeds EVOLVEpro at *k* = 16 (86.5% versus 85.6%). Thus, a stable leading configuration does not imply that the full method ranking is stable. See table E.8.

**Table E.8:** Identifying beneficial single-point mutations (Ladder A, 80 measurements). Each method nominates *k* ∈ {4, 8, 16} candidate variants from its final ranking. Reported values are means across 487 datasets, with 95% bootstrap confidence intervals (1,000 resamples) given in brackets. UniqPos counts distinct mutated positions among nominated top-10% variants; all other metrics are reported as percentages. Boldface marks the highest mean for each nomination size and metric among the configurations shown.

| **Method** | ***k*** | **Precision@*k* ↑** |  |  | **Recall@*k* ↑** | **FoundTop1 ↑** | **UniqPos ↑** |
|  |  | **top 10%** | **top 5%** | **top 1%** |  |  |  |
|---|---|---|---|---|---|---|---|
| *Zero-shot (no labeled variants)* |  |  |  |  |  |  |  |
| ESM-2 650M | 4 | 33.7<br>[31.2, 36.3] | 21.3<br>[19.2, 23.4] | 6.9<br>[5.5, 8.4] | 2.5<br>[1.7, 3.3] | 2.7<br>[1.2, 4.1] | 1.1<br>[1.0, 1.1] |
|  | 8 | 32.1<br>[30.0, 34.2] | 19.9<br>[18.1, 21.6] | 6.3<br>[5.3, 7.5] | 4.5<br>[3.7, 5.4] | 5.1<br>[3.3, 7.2] | 1.8<br>[1.7, 1.9] |
|  | 16 | 30.0<br>[28.3, 31.8] | 18.0<br>[16.6, 19.4] | 5.3<br>[4.5, 6.2] | 6.7<br>[5.9, 7.5] | 7.8<br>[5.5, 10.3] | 3.0<br>[2.9, 3.2] |
| SaProt-650M | 4 | 36.0<br>[33.4, 39.0] | 24.4<br>[22.0, 27.0] | 9.0<br>[7.4, 10.7] | 3.6<br>[2.7, 4.6] | 3.9<br>[2.5, 5.7] | 1.1<br>[1.0, 1.2] |
|  | 8 | 35.2<br>[33.1, 37.6] | 22.8<br>[21.0, 24.8] | 7.7<br>[6.5, 9.0] | 5.5<br>[4.5, 6.5] | 5.3<br>[3.5, 7.2] | 1.9<br>[1.8, 2.0] |
|  | 16 | 32.2<br>[30.4, 33.9] | 19.6<br>[18.1, 21.1] | 6.2<br>[5.4, 7.1] | 7.7<br>[6.8, 8.6] | 8.8<br>[6.6, 11.3] | 3.2<br>[3.0, 3.3] |
| *Supervised few-shot (sees 80 labeled variants, full-pool ranking)* |  |  |  |  |  |  |  |
| Kermut (random) | 4 | 65.0<br>[63.1, 67.0] | 53.5<br>[51.5, 55.5] | 22.7<br>[21.3, 24.1] | 9.5<br>[8.6, 10.3] | 10.7<br>[9.2, 12.2] | 1.8<br>[1.8, 1.9] |
|  | 8 | 61.8<br>[59.9, 63.6] | 47.7<br>[45.9, 49.5] | 17.3<br>[16.2, 18.4] | 12.5<br>[11.5, 13.4] | 13.8<br>[12.1, 15.5] | 3.0<br>[2.9, 3.0] |
|  | 16 | 56.6<br>[54.9, 58.4] | 40.8<br>[39.2, 42.4] | 12.7<br>[11.9, 13.5] | 16.5<br>[15.4, 17.6] | 18.7<br>[16.8, 20.8] | 4.7<br>[4.6, 4.8] |
| *Active learning (16 initial + 4 rounds × 16 = 80 variants total)* |  |  |  |  |  |  |  |
| EVOLVEpro (ESM-2 15B) | 4 | 98.7<br>[98.4, 99.0] | 91.4<br>[90.4, 92.3] | 47.6<br>[45.6, 49.6] | 19.8<br>[18.2, 21.4] | 21.7<br>[19.6, 24.1] | 2.3<br>[2.3, 2.4] |
|  | 8 | 95.4<br>[94.7, 96.0] | 80.9<br>[79.6, 82.3] | 31.3<br>[29.6, 32.8] | 22.1<br>[20.6, 23.8] | 22.5<br>[20.3, 25.0] | 3.6<br>[3.5, 3.6] |
|  | 16 | 85.6<br>[84.4, 86.8] | 62.5<br>[60.8, 64.3] | 17.6<br>[16.5, 18.5] | 23.3<br>[21.8, 24.8] | 23.2<br>[21.0, 25.7] | 5.4<br>[5.3, 5.5] |
| Kermut | 4 | 94.6<br>[93.8, 95.3] | 88.6<br>[87.4, 89.8] | 53.0<br>[50.6, 55.5] | 24.9<br>[22.8, 27.2] | 25.6<br>[22.9, 28.4] | 2.2<br>[2.2, 2.3] |
|  | 8 | 92.5<br>[91.5, 93.4] | 82.2<br>[80.6, 83.7] | 36.8<br>[34.7, 39.1] | 26.8<br>[24.8, 28.9] | 26.5<br>[23.8, 29.4] | 3.5<br>[3.4, 3.6] |
|  | 16 | 86.5<br>[85.0, 87.8] | 68.6<br>[66.4, 70.5] | 20.9<br>[19.6, 22.3] | 27.8<br>[26.0, 29.8] | 27.9<br>[25.1, 31.0] | 5.4<br>[5.3, 5.6] |
| EvolveRank (SaProt-1.3B) | 4 | **99.7<br>[99.6, 99.8]** | **97.8<br>[97.4, 98.3]** | **67.6<br>[65.4, 69.6]** | **33.4<br>[31.0, 36.0]** | **36.4<br>[33.2, 39.7]** | **2.7<br>[2.7, 2.8]** |
|  | 8 | **98.5<br>[98.2, 98.8]** | **92.1<br>[91.0, 93.1]** | **46.8<br>[44.6, 49.0]** | **34.0<br>[31.8, 36.2]** | **36.5<br>[33.3, 39.8]** | **4.3<br>[4.2, 4.4]** |
|  | 16 | **92.6<br>[91.7, 93.5]** | **77.5<br>[75.6, 79.2]** | **25.6<br>[24.2, 27.0]** | **34.2<br>[32.1, 36.2]** | **37.0<br>[33.8, 40.3]** | **6.7<br>[6.6, 6.9]** |

#### E.4.2 Ladder A: 480 measurements

EvolveRank with SaProt-1.3B retains the highest mean on all six metrics at *k* = 8, 16, 32, 64, 96. The complete ordering is unchanged for top-10% precision, Recall@*k*, and UniqPos. Other metrics have changes in ordering or ties. For example, EVOLVEpro exceeds adaptive Kermut in top-5% precision at *k* = 16 (97.8% versus 87.2%), while Kermut has the higher mean at *k* = 96 (45.1% versus 44.4%). These are comparisons within the same acquisition configuration. Comparing the 80- and 480-measurement tables additionally changes acquisition batch size. See table E.9.

**Table E.9:** Identifying beneficial single-point mutations (Ladder A, 480 measurements). Each method nominates *k* ∈ {8, 16, 32, 64, 96} candidate variants from its final ranking. Reported values are means across 487 datasets, with 95% bootstrap confidence intervals (1,000 resamples) given in brackets. UniqPos counts distinct mutated positions among nominated top-10% variants; all other metrics are reported as percentages. Boldface marks the highest mean for each nomination size and metric among the configurations shown.

| **Method** | ***k*** | **Precision@*k*** ↑ |  |  | **Recall@*k*** ↑ | **FoundTop1** ↑ | **UniqPos** ↑ |
|  |  | **top 10%** | **top 5%** | **top 1%** |  |  |  |
|---|---|---|---|---|---|---|---|
| *Zero-shot (no labeled variants)* |  |  |  |  |  |  |  |
| ESM-2 650M | 8 | 32.1<br>[30.0, 34.2] | 19.9<br>[18.1, 21.6] | 6.3<br>[5.3, 7.5] | 4.5<br>[3.7, 5.4] | 5.1<br>[3.3, 7.2] | 1.8<br>[1.7, 1.9] |
|  | 16 | 30.0<br>[28.3, 31.8] | 18.0<br>[16.6, 19.4] | 5.3<br>[4.5, 6.2] | 6.7<br>[5.9, 7.5] | 7.8<br>[5.5, 10.3] | 3.0<br>[2.9, 3.2] |
|  | 32 | 27.1<br>[25.8, 28.4] | 15.6<br>[14.6, 16.7] | 4.2<br>[3.6, 4.8] | 9.3<br>[8.6, 10.1] | 10.9<br>[8.2, 13.6] | 5.0<br>[4.8, 5.2] |
|  | 64 | 24.5<br>[23.5, 25.6] | 13.5<br>[12.7, 14.3] | 3.4<br>[3.0, 3.9] | 14.5<br>[13.7, 15.4] | 17.9<br>[14.8, 21.1] | 8.3<br>[7.9, 8.5] |
|  | 96 | 22.6<br>[21.7, 23.5] | 12.2<br>[11.5, 12.9] | 2.9<br>[2.5, 3.4] | 18.8<br>[17.9, 19.8] | 21.8<br>[18.5, 25.3] | 10.8<br>[10.4, 11.1] |
| SaProt-650M | 8 | 35.2<br>[33.1, 37.6] | 22.8<br>[21.0, 24.8] | 7.7<br>[6.5, 9.0] | 5.5<br>[4.5, 6.5] | 5.3<br>[3.5, 7.2] | 1.9<br>[1.8, 2.0] |
|  | 16 | 32.2<br>[30.4, 33.9] | 19.6<br>[18.1, 21.1] | 6.2<br>[5.4, 7.1] | 7.7<br>[6.8, 8.6] | 8.8<br>[6.6, 11.3] | 3.2<br>[3.0, 3.3] |
|  | 32 | 29.5<br>[28.0, 30.9] | 17.2<br>[16.1, 18.4] | 5.0<br>[4.4, 5.6] | 10.6<br>[9.7, 11.5] | 12.7<br>[10.3, 15.8] | 5.4<br>[5.2, 5.6] |
|  | 64 | 26.4<br>[25.3, 27.6] | 14.7<br>[13.9, 15.6] | 3.8<br>[3.4, 4.4] | 15.9<br>[15.0, 16.9] | 20.5<br>[17.0, 24.0] | 8.8<br>[8.4, 9.1] |
|  | 96 | 24.4<br>[23.5, 25.4] | 13.1<br>[12.4, 13.8] | 3.2<br>[2.9, 3.7] | 20.3<br>[19.3, 21.4] | 25.1<br>[21.4, 28.7] | 11.6<br>[11.2, 11.9] |
| *Supervised few-shot (sees 480 labeled variants, full-pool ranking)* |  |  |  |  |  |  |  |
| Kermut (random) | 8 | 78.6<br>[76.5, 80.5] | 69.3<br>[66.9, 71.6] | 39.0<br>[36.9, 41.3] | 30.2<br>[28.2, 32.2] | 37.9<br>[34.7, 41.2] | 3.3<br>[3.2, 3.4] |
|  | 16 | 76.5<br>[74.5, 78.4] | 65.0<br>[62.8, 67.3] | 28.1<br>[26.7, 29.5] | 35.6<br>[33.6, 37.6] | 44.5<br>[41.3, 47.7] | 5.5<br>[5.4, 5.7] |
|  | 32 | 72.4<br>[70.5, 74.3] | 57.0<br>[55.1, 58.9] | 18.3<br>[17.5, 19.2] | 40.8<br>[38.8, 42.8] | 51.2<br>[47.9, 54.6] | 9.2<br>[9.0, 9.4] |
|  | 64 | 64.7<br>[62.9, 66.3] | 43.2<br>[41.8, 44.5] | 11.4<br>[10.8, 12.0] | 46.0<br>[44.0, 47.9] | 57.6<br>[54.2, 61.0] | 14.6<br>[14.3, 14.9] |
|  | 96 | 57.1<br>[55.7, 58.5] | 34.5<br>[33.4, 35.5] | 8.5<br>[8.0, 9.1] | 49.9<br>[47.8, 51.8] | 61.6<br>[58.1, 64.9] | 18.4<br>[18.0, 18.8] |
| *Active learning (96 initial + 4 rounds × 96 = 480 variants total)* |  |  |  |  |  |  |  |
| EVOLVEpro (ESM-2 15B) | 8 | 99.9<br>[99.7, 99.9] | 99.4<br>[99.1, 99.6] | 73.9<br>[72.3, 75.4] | 53.5<br>[51.3, 55.7] | 64.4<br>[61.0, 67.8] | 4.4<br>[4.2, 4.5] |
|  | 16 | 99.7<br>[99.5, 99.9] | 97.8<br>[97.2, 98.3] | 49.1<br>[47.8, 50.4] | 58.0<br>[55.9, 60.1] | 66.8<br>[63.4, 70.2] | 7.4<br>[7.2, 7.6] |
|  | 32 | 98.9<br>[98.5, 99.2] | 89.2<br>[88.2, 90.2] | 27.7<br>[26.8, 28.7] | 61.4<br>[59.4, 63.4] | 67.5<br>[64.2, 70.8] | 12.5<br>[12.2, 12.9] |
|  | 64 | 91.9<br>[91.2, 92.7] | 62.2<br>[61.0, 63.5] | 14.5<br>[13.9, 15.3] | 63.3<br>[61.2, 65.4] | 67.9<br>[64.5, 71.2] | 20.1<br>[19.6, 20.7] |
|  | 96 | 77.5<br>[76.5, 78.6] | 44.4<br>[43.4, 45.6] | 9.9<br>[9.4, 10.5] | 64.4<br>[62.3, 66.4] | 68.0<br>[64.7, 71.3] | 24.6<br>[24.0, 25.2] |
| Kermut | 8 | 95.7<br>[94.9, 96.5] | 90.8<br>[89.5, 92.1] | 63.6<br>[61.3, 66.0] | 48.1<br>[45.6, 50.5] | 56.0<br>[52.0, 59.9] | 3.9<br>[3.7, 4.0] |
|  | 16 | 94.0<br>[93.0, 94.8] | 87.2<br>[85.7, 88.6] | 45.0<br>[43.2, 46.6] | 53.5<br>[51.3, 55.7] | 60.9<br>[57.1, 64.8] | 6.4<br>[6.2, 6.6] |
|  | 32 | 90.8<br>[89.6, 91.9] | 79.4<br>[77.6, 81.1] | 26.9<br>[25.7, 28.1] | 57.6<br>[55.4, 59.8] | 64.8<br>[61.1, 68.6] | 10.7<br>[10.4, 11.0] |
|  | 64 | 83.8<br>[82.3, 85.1] | 59.7<br>[58.1, 61.3] | 15.0<br>[14.3, 15.9] | 60.8<br>[58.7, 63.0] | 67.9<br>[64.3, 71.6] | 17.0<br>[16.6, 17.5] |
|  | 96 | 74.1<br>[72.6, 75.5] | 45.1<br>[43.8, 46.5] | 10.5<br>[10.0, 11.2] | 63.2<br>[61.0, 65.2] | 69.1<br>[65.3, 72.7] | 21.2<br>[20.7, 21.7] |
| **Method** | ***k*** | **Precision@*k*** ↑ |  |  | **Recall@*k*** ↑ | **FoundTop1** ↑ | **UniqPos** ↑ |
|  |  | **top 10%** | **top 5%** | **top 1%** |  |  |  |
| EvolveRank (SaProt-1.3B) | 8 | **99.9**<br>**[99.9, 100.0]** | **99.9**<br>**[99.9, 99.9]** | **92.6**<br>**[91.7, 93.4]** | **71.5**<br>**[69.1, 73.9]** | **73.8**<br>**[70.8, 76.9]** | **5.2**<br>**[5.1, 5.4]** |
|  | 16 | **99.9**<br>**[99.8, 99.9]** | **99.8**<br>**[99.8, 99.9]** | **60.6**<br>**[59.3, 61.9]** | **73.3**<br>**[70.8, 75.5]** | **73.9**<br>**[70.8, 76.9]** | **8.9**<br>**[8.7, 9.1]** |
|  | 32 | **99.7**<br>**[99.7, 99.8]** | **98.6**<br>**[98.3, 98.8]** | **31.5**<br>**[30.5, 32.5]** | **74.2**<br>**[71.8, 76.5]** | **73.9**<br>**[70.8, 77.0]** | **14.9**<br>**[14.5, 15.3]** |
|  | 64 | **98.6**<br>**[98.3, 98.8]** | **72.5**<br>**[71.3, 73.8]** | **16.0**<br>**[15.4, 16.7]** | **74.4**<br>**[72.0, 76.7]** | **74.1**<br>**[71.0, 77.1]** | **23.9**<br>**[23.3, 24.5]** |
|  | 96 | **87.7**<br>**[86.7, 88.6]** | **50.2**<br>**[49.1, 51.4]** | **10.8**<br>**[10.3, 11.3]** | **74.3**<br>**[71.9, 76.6]** | **74.3**<br>**[71.1, 77.3]** | **28.6**<br>**[27.9, 29.3]** |

#### E.4.3 Ladder B: all 44 landscapes

The Kermut–EvolveRank ensemble has the highest mean top-10% precision, top-1% precision, and FoundTop1 at all three nomination sizes. Kermut alone leads on top-5% precision and Recall@*k* at *k* = 4, while the ensemble leads on these metrics at *k* = 8 and 16. At *k* = 8 and 16, the ensemble therefore has the highest mean on all five metrics among the seven configurations. The complete ordering changes with *k* for every metric. See table E.10.

**Table E.10:** Constructing higher-order variants (Ladder B): all landscapes. Each method is trained on single and double mutants and nominates *k* ∈ {4, 8, 16} held-out variants of mutational order ≥ 3. Reported values are averaged over 10 replicate splits per landscape and then across the 44 landscapes, with 95% bootstrap confidence intervals (1,000 resamples) given in brackets. All metrics are reported as percentages. Boldface marks the highest mean for each nomination size and metric among the configurations shown.

| **Method** | ***k*** | **Precision@*k* ↑** |  |  | **Recall@*k* ↑** | **FoundTop1 ↑** |
|  |  | **top 10%** | **top 5%** | **top 1%** |  |  |
|---|---|---|---|---|---|---|
| Additive regression | 4 | 54.0<br>[45.6, 62.7] | 41.6<br>[33.9, 50.3] | 18.7<br>[14.7, 23.3] | 28.8<br>[22.7, 35.6] | 39.8<br>[31.4, 49.1] |
|  | 8 | 48.9<br>[41.4, 56.8] | 34.7<br>[28.7, 41.4] | 12.7<br>[10.3, 15.5] | 34.4<br>[28.2, 41.2] | 49.8<br>[40.9, 60.0] |
|  | 16 | 40.0<br>[34.3, 46.5] | 25.3<br>[21.2, 30.1] | 8.0<br>[6.6, 9.6] | 41.2<br>[35.3, 47.3] | 58.0<br>[48.6, 68.4] |
| MULTI-evolve | 4 | 52.9<br>[44.8, 61.8] | 39.9<br>[32.0, 48.4] | 17.9<br>[13.9, 22.5] | 28.5<br>[22.2, 35.6] | 38.9<br>[30.7, 48.2] |
|  | 8 | 48.5<br>[40.9, 56.5] | 33.6<br>[27.5, 40.7] | 12.3<br>[9.9, 15.1] | 34.1<br>[27.8, 41.1] | 47.0<br>[38.4, 57.0] |
|  | 16 | 39.9<br>[34.1, 46.5] | 24.9<br>[20.8, 29.9] | 7.9<br>[6.4, 9.7] | 41.2<br>[35.3, 47.4] | 58.9<br>[49.3, 68.9] |
| Kermut | 4 | 56.6<br>[47.7, 65.5] | **43.8**<br>**[35.8, 52.0]** | 18.9<br>[14.8, 23.5] | **29.5**<br>**[23.5, 36.6]** | 39.3<br>[31.1, 48.9] |
|  | 8 | 50.0<br>[42.1, 58.4] | 35.3<br>[28.7, 42.3] | 12.9<br>[10.5, 15.7] | 35.3<br>[29.1, 42.4] | 49.1<br>[40.0, 59.3] |
|  | 16 | 41.3<br>[34.8, 48.4] | 26.0<br>[21.4, 31.0] | 8.2<br>[6.7, 9.9] | 42.1<br>[35.8, 48.4] | 59.1<br>[50.5, 68.6] |
| EVOLVEpro (ESM-2 15B) | 4 | 52.2<br>[44.3, 61.0] | 38.4<br>[31.1, 46.3] | 16.1<br>[11.9, 20.9] | 24.7<br>[19.5, 31.0] | 33.2<br>[24.5, 42.7] |
|  | 8 | 46.0<br>[39.1, 53.7] | 31.5<br>[26.0, 37.8] | 11.1<br>[8.7, 13.9] | 30.7<br>[25.8, 36.5] | 43.6<br>[34.5, 53.9] |
|  | 16 | 37.2<br>[31.8, 43.6] | 23.3<br>[19.6, 27.9] | 7.2<br>[5.8, 8.9] | 37.3<br>[32.1, 42.6] | 54.3<br>[45.7, 63.6] |
| EvolveRank (ESM-2 15B) | 4 | 55.3<br>[47.3, 64.4] | 40.6<br>[32.6, 49.2] | 17.2<br>[12.8, 22.3] | 26.5<br>[21.0, 32.9] | 33.0<br>[25.2, 42.3] |
|  | 8 | 49.4<br>[42.6, 57.2] | 34.3<br>[28.3, 41.4] | 12.1<br>[9.6, 15.3] | 33.8<br>[28.1, 40.5] | 44.1<br>[35.2, 54.5] |
|  | 16 | 39.8<br>[34.5, 46.2] | 24.8<br>[20.9, 29.6] | 7.7<br>[6.3, 9.5] | 40.5<br>[35.0, 46.5] | 56.8<br>[47.9, 66.6] |
| **Method** | ***k*** | **Precision@*k* ↑** |  |  | **Recall@*k* ↑** | **FoundTop1 ↑** |
|  |  | **top 10%** | **top 5%** | **top 1%** |  |  |
| EvolveRank (SaProt-650M) | 4 | 53.5<br>[45.5, 62.2] | 40.3<br>[32.9, 48.6] | 16.9<br>[13.0, 21.4] | 26.3<br>[20.9, 32.3] | 33.2<br>[25.5, 42.0] |
|  | 8 | 48.3<br>[41.0, 56.5] | 34.5<br>[28.1, 41.6] | 12.3<br>[9.8, 15.3] | 32.7<br>[27.2, 38.6] | 46.4<br>[38.2, 55.7] |
|  | 16 | 40.0<br>[34.0, 46.8] | 25.2<br>[20.8, 30.4] | 8.0<br>[6.5, 9.8] | 40.3<br>[35.0, 46.1] | 58.0<br>[48.9, 67.0] |
| Kermut + EvolveR-ank (ESM-2 15B) | 4 | **57.3**<br>**[48.6, 66.3]** | 43.5<br>[35.3, 52.2] | **19.4**<br>**[15.2, 24.0]** | 29.2<br>[23.2, 36.1] | **40.2**<br>**[31.8, 49.5]** |
|  | 8 | **50.9**<br>**[43.3, 59.2]** | **36.1**<br>**[29.8, 43.2]** | **13.2**<br>**[10.7, 16.2]** | **35.4**<br>**[29.5, 42.2]** | **50.0**<br>**[40.9, 60.0]** |
|  | 16 | **41.9**<br>**[35.8, 48.6]** | **26.6**<br>**[22.2, 31.4]** | **8.3**<br>**[6.8, 10.0]** | **43.0**<br>**[37.1, 49.4]** | **59.5**<br>**[50.2, 69.5]** |

#### E.4.4 Ladder B: more additive half (22 landscapes)

Kermut has the highest mean top-10% precision, top-5% precision, and Recall@*k* at *k* = 4, 8, 16. The leading method for top-1% precision changes from the ensemble at *k* = 4 to a Kermut–ensemble tie at *k* = 8 and Kermut at *k* = 16. FoundTop1 is highest for the ensemble at *k* = 4, tied between additive regression and Kermut at *k* = 8, and highest for Kermut at *k* = 16. The full ranking is not invariant across nomination sizes. See table E.11.

**Table E.11:** Constructing higher-order variants (Ladder B): more additive landscapes. Each method is trained on single and double mutants and nominates *k* ∈ {4, 8, 16} held-out variants of mutational order ≥ 3. The 22 landscapes form the more additive half of the benchmark, split at the median fraction of reciprocal-sign epistatic motifs. Reported values are averaged over 10 replicate splits per landscape and then across the 22 landscapes, with 95% bootstrap confidence intervals (1,000 resamples) given in brackets. All metrics are reported as percentages. Boldface marks the highest mean for each nomination size and metric among the configurations shown.

| **Method** | ***k*** | **Precision@*k* ↑** |  |  | **Recall@*k* ↑** | **FoundTop1 ↑** |
|  |  | **top 10%** | **top 5%** | **top 1%** |  |  |
|---|---|---|---|---|---|---|
| Additive regression | 4 | 69.9<br>[61.4, 78.6] | 53.2<br>[43.5, 63.3] | 23.0<br>[18.2, 28.0] | 35.5<br>[26.8, 43.8] | 45.5<br>[34.1, 55.9] |
|  | 8 | 64.1<br>[56.6, 71.9] | 44.8<br>[37.9, 53.2] | 15.7<br>[13.1, 18.8] | 43.4<br>[34.9, 52.1] | **59.1<br>[47.3, 69.5]** |
|  | 16 | 52.4<br>[45.9, 58.9] | 33.0<br>[28.4, 38.6] | 10.0<br>[8.5, 11.9] | 51.8<br>[44.0, 59.7] | 69.5<br>[59.1, 80.0] |
| MULTI-evolve | 4 | 67.2<br>[58.0, 76.8] | 50.7<br>[40.5, 61.2] | 22.5<br>[17.4, 27.8] | 35.3<br>[26.2, 44.7] | 47.3<br>[35.4, 58.2] |
|  | 8 | 62.7<br>[54.4, 71.2] | 43.2<br>[35.4, 52.4] | 15.3<br>[12.6, 18.4] | 42.8<br>[33.4, 52.4] | 55.9<br>[43.6, 67.3] |
|  | 16 | 51.8<br>[45.6, 58.9] | 32.2<br>[27.6, 38.2] | 9.9<br>[8.2, 12.0] | 51.4<br>[42.6, 59.9] | 70.0<br>[58.2, 80.5] |
| Kermut | 4 | **73.2<br>[64.7, 81.8]** | **57.3<br>[48.4, 66.9]** | 23.4<br>[18.9, 28.3] | **36.7<br>[28.1, 45.3]** | 45.5<br>[35.0, 55.9] |
|  | 8 | **65.8<br>[58.0, 74.2]** | **46.5<br>[39.3, 55.2]** | **16.3<br>[13.6, 19.5]** | **45.4<br>[37.3, 53.9]** | **59.1<br>[46.8, 70.9]** |
|  | 16 | **54.2<br>[47.2, 62.6]** | **34.4<br>[28.8, 41.1]** | **10.5<br>[8.7, 12.6]** | **53.7<br>[45.3, 61.7]** | **70.5<br>[59.5, 80.0]** |
| EVOLVEpro (ESM-2 15B) | 4 | 63.3<br>[54.4, 72.7] | 45.2<br>[36.7, 54.3] | 17.6<br>[12.6, 23.1] | 27.4<br>[20.6, 34.5] | 33.2<br>[22.7, 44.1] |
|  | 8 | 56.0<br>[48.1, 64.8] | 38.1<br>[31.6, 45.9] | 12.4<br>[9.4, 15.8] | 35.6<br>[29.0, 42.1] | 47.3<br>[35.9, 58.6] |
|  | 16 | 45.9<br>[39.0, 53.4] | 28.6<br>[23.8, 34.3] | 8.4<br>[6.6, 10.7] | 44.0<br>[36.8, 51.3] | 59.5<br>[49.5, 68.6] |
| EvolveRank (ESM-2 15B) | 4 | 67.8<br>[58.4, 77.5] | 49.1<br>[39.5, 59.1] | 19.9<br>[14.5, 26.3] | 30.3<br>[23.0, 38.2] | 36.4<br>[25.4, 48.2] |
|  | 8 | 59.8<br>[51.5, 69.1] | 41.1<br>[33.8, 50.2] | 14.1<br>[10.8, 18.1] | 40.4<br>[32.7, 48.2] | 49.5<br>[36.8, 60.9] |
|  | 16 | 48.8<br>[42.2, 56.5] | 30.2<br>[25.4, 36.2] | 9.0<br>[7.2, 11.3] | 47.9<br>[39.9, 56.2] | 61.4<br>[48.6, 72.7] |
| **Method** | ***k*** | **Precision@*k* ↑** |  |  | **Recall@*k* ↑** | **FoundTop1 ↑** |
|  |  | **top 10%** | **top 5%** | **top 1%** |  |  |
| EvolveRank (SaProt-650M) | 4 | 65.6<br>[56.0, 75.6] | 50.5<br>[40.8, 60.8] | 19.9<br>[14.8, 25.0] | 31.7<br>[24.1, 39.3] | 40.5<br>[29.1, 51.4] |
|  | 8 | 60.2<br>[51.9, 69.3] | 43.5<br>[35.6, 52.9] | 15.0<br>[11.9, 18.8] | 40.6<br>[32.8, 48.7] | 55.5<br>[42.7, 67.3] |
|  | 16 | 50.1<br>[42.8, 58.4] | 31.8<br>[26.2, 38.8] | 9.9<br>[8.0, 12.2] | 48.6<br>[40.9, 56.4] | 68.2<br>[55.0, 79.6] |
| Kermut + EvolveR-ank (ESM-2 15B) | 4 | 71.7<br>[63.2, 80.2] | 55.0<br>[46.5, 64.9] | **24.2<br>[19.8, 29.2]** | 35.5<br>[27.6, 43.4] | **47.7<br>[36.8, 58.6]** |
|  | 8 | 64.5<br>[56.8, 73.4] | 45.3<br>[38.3, 53.9] | **16.3<br>[13.6, 19.4]** | 44.0<br>[35.7, 52.2] | 58.6<br>[46.8, 70.0] |
|  | 16 | 53.5<br>[47.4, 60.9] | 33.9<br>[29.2, 39.9] | 10.3<br>[8.6, 12.4] | 53.4<br>[45.5, 61.5] | 70.0<br>[59.5, 80.5] |

#### E.4.5 Ladder B: more epistatic half (22 landscapes)

EvolveRank with ESM-2 15B has the highest mean top-10% precision at all three *k* values, tied with the ensemble at *k* = 4. Its top-10% advantage relative to Kermut therefore persists across the evaluated nomination sizes. Other endpoints show different patterns: FoundTop1 is highest for additive regression at *k* = 4, the ensemble at *k* = 8, and EvolveRank with ESM-2 15B at *k* = 16. The regime-dependent precision pattern is therefore more stable than a claim that one method is best on every metric. See table E.12.

**Table E.12:**
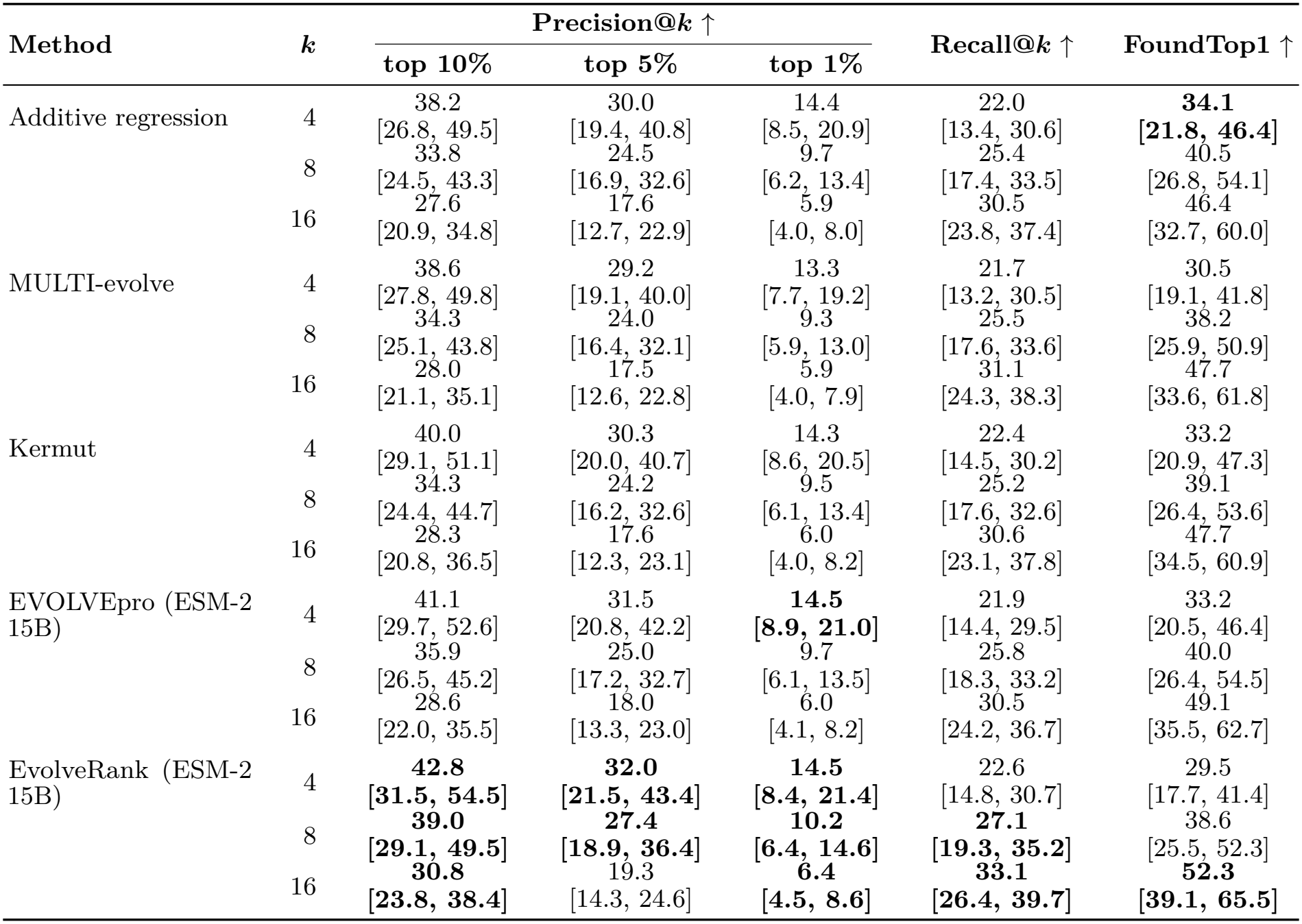
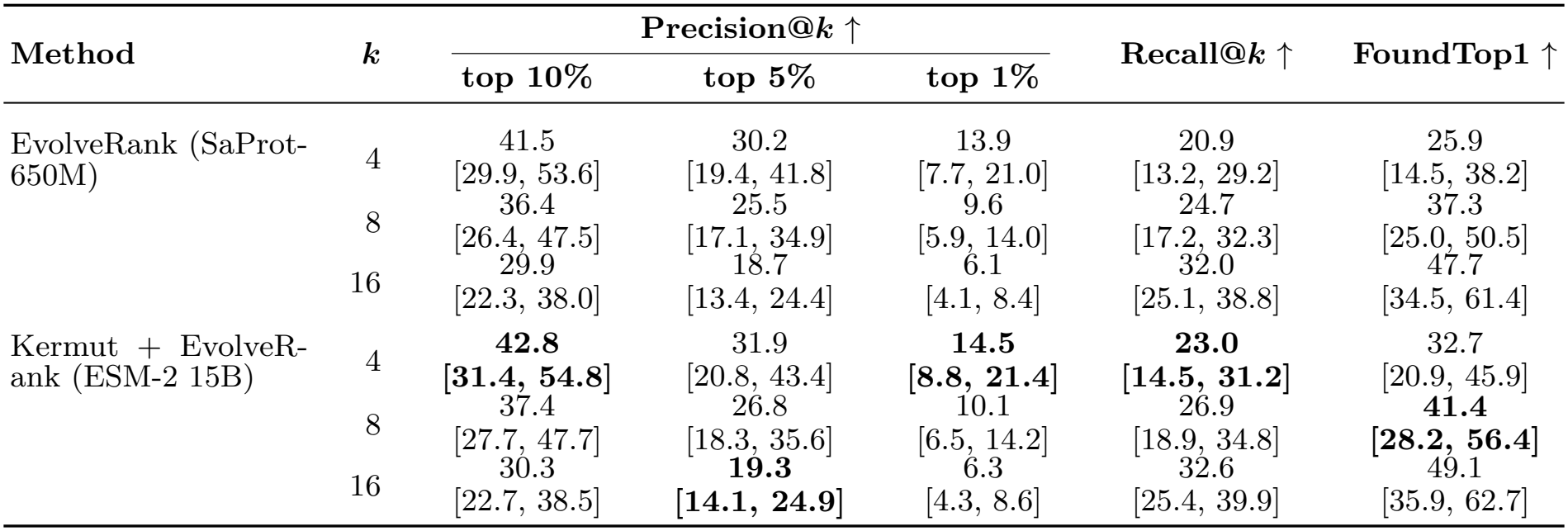
Constructing higher-order variants (Ladder B): more epistatic landscapes. Each method is trained on single and double mutants and nominates *k* ∈ {4, 8, 16} held-out variants of mutational order ≥ 3. The 22 landscapes form the more epistatic half of the benchmark, split at the median fraction of reciprocal-sign epistatic motifs. Reported values are averaged over 10 replicate splits per landscape and then across the 22 landscapes, with 95% bootstrap confidence intervals (1,000 resamples) given in brackets. All metrics are reported as percentages. Boldface marks the highest mean for each nomination size and metric among the configurations shown.

#### E.4.6 Lattice: 80 measurements

Warm-start EvolveRank has the highest mean precision at all three thresholds and the highest FoundTop1 at *k* = 4, 8, 16. It also leads on Recall@*k* at *k* = 4 and 8, while the Kermut–EvolveRank ensemble leads at *k* = 16. This comparison includes a change in initialization: warm-start EvolveRank starts from zero-shot top-16 variants. Among the other ten configurations, method ordering is also metric- and *k*-dependent. All comparisons use the same total 80-measurement budget, and the ensemble components share one acquisition trajectory. See table E.13.

**Table E.13:** Lattice benchmark at 80 measurements, averaged over protein families. Each method nominates *k* ∈ {4, 8, 16} variants from its final ranking. Warm-start EvolveRank uses ESM-2 650M zero-shot predictions to select the initial 16 measured variants, replacing random initialization within the same total budget of 80 measurements. Results are averaged over 10 campaigns per landscape, then within each protein family, with equal weight assigned to the six families (DHFR, GB1, ParD2, ParD3, TEV and TrpB; the 10 TrpB landscapes are pooled). Values are percentages, with 95% bootstrap confidence intervals (1,000 resamples of the six families) given in brackets. Boldface marks the highest mean for each nomination size and metric among the configurations shown.

| **Method** | ***k*** | **Precision@*k* ↑** |  |  | **Recall@*k* ↑** | **FoundTop1 ↑** |
|  |  | **top 10%** | **top 5%** | **top 1%** |  |  |
|---|---|---|---|---|---|---|
| *Individual methods (shared random init)* |  |  |  |  |  |  |
| ALDE (boosting + greedy) | 4 | 85.6<br>[69.0, 100.0] | 83.4<br>[65.9, 98.8] | 69.2<br>[52.6, 85.0] | 12.1<br>[2.5, 21.7] | 18.2<br>[3.2, 33.3] |
|  | 8 | 84.2<br>[66.7, 100.0] | 81.0<br>[63.5, 97.9] | 64.9<br>[46.6, 82.3] | 15.5<br>[5.4, 26.0] | 20.2<br>[3.5, 38.3] |
|  | 16 | 82.7<br>[64.9, 99.6] | 77.5<br>[58.8, 95.9] | 56.5<br>[40.6, 72.1] | 17.6<br>[5.3, 31.4] | 21.8<br>[5.2, 38.5] |
| Kermut without zero-shot prior | 4 | 86.9<br>[76.3, 97.5] | 82.2<br>[70.3, 93.8] | 71.0<br>[56.5, 85.0] | 18.7<br>[6.7, 29.5] | 19.2<br>[6.7, 30.8] |
|  | 8 | 84.5<br>[71.5, 97.1] | 79.9<br>[65.9, 93.3] | 67.3<br>[51.1, 82.7] | 20.1<br>[7.4, 33.3] | 20.0<br>[6.7, 31.7] |
|  | 16 | 82.6<br>[67.2, 96.8] | 77.3<br>[61.1, 91.9] | 63.6<br>[45.8, 79.8] | 19.8<br>[7.0, 32.8] | 23.5<br>[8.3, 38.3] |
| EVOLVEpro (ESM-2 15B) | 4 | 94.7<br>[87.2, 99.3] | 91.9<br>[82.7, 98.8] | 73.2<br>[57.1, 87.9] | 13.5<br>[5.8, 20.6] | 13.0<br>[1.7, 28.3] |
|  | 8 | 91.4<br>[79.4, 99.4] | 86.7<br>[71.2, 98.5] | 69.3<br>[51.1, 86.0] | 17.1<br>[7.5, 27.1] | 13.8<br>[1.7, 28.8] |
|  | 16 | 86.8<br>[70.3, 99.2] | 82.5<br>[62.4, 98.5] | 61.6<br>[44.7, 78.3] | 18.5<br>[7.3, 29.0] | 17.7<br>[6.7, 31.3] |
| EvolveRank (ESM-2 650M) | 4 | 99.3<br>[98.4, 100.0] | 97.0<br>[93.8, 99.6] | 85.2<br>[72.6, 97.1] | 16.3<br>[5.4, 30.4] | 15.2<br>[1.8, 33.3] |
|  | 8 | 96.5<br>[94.4, 98.4] | 91.5<br>[84.6, 97.3] | 77.7<br>[63.1, 90.2] | 17.5<br>[7.7, 27.3] | 15.2<br>[1.8, 33.3] |
|  | 16 | 91.3<br>[84.7, 97.3] | 85.6<br>[75.0, 95.9] | 68.2<br>[53.8, 80.4] | 19.8<br>[7.3, 32.7] | 15.2<br>[1.8, 33.3] |
| **Method** | ***k*** | **Precision@*k* ↑** |  |  | **Recall@*k* ↑** | **FoundTop1 ↑** |
|  |  | **top 10%** | **top 5%** | **top 1%** |  |  |
| EvolveRank (ESM-2 15B) | 4 | 97.0<br>[93.7, 99.2] | 92.0<br>[87.4, 96.5] | 79.0<br>[60.2, 94.6] | 25.4<br>[9.1, 41.2] | 22.7<br>[4.3, 41.0] |
|  | 8 | 95.1<br>[92.2, 97.9] | 85.7<br>[76.7, 94.0] | 74.1<br>[53.0, 92.3] | 25.1<br>[9.7, 39.5] | 23.0<br>[4.7, 41.3] |
|  | 16 | 88.9<br>[80.4, 96.8] | 80.1<br>[65.5, 93.6] | 67.8<br>[47.0, 87.6] | 27.5<br>[10.5, 43.8] | 23.2<br>[4.8, 41.5] |
| EvolveRank (SaProt-650M) | 4 | 97.6<br>[93.4, 100.0] | 92.8<br>[84.0, 99.2] | 80.3<br>[65.3, 95.0] | 26.2<br>[7.5, 45.0] | 21.7<br>[5.0, 38.3] |
|  | 8 | 94.6<br>[87.8, 99.4] | 88.3<br>[75.4, 98.1] | 76.2<br>[58.7, 93.5] | 27.4<br>[8.0, 46.8] | 23.3<br>[5.0, 43.3] |
|  | 16 | 89.7<br>[78.0, 98.6] | 82.7<br>[66.7, 96.2] | 70.2<br>[52.7, 87.6] | 26.4<br>[7.9, 45.0] | 23.8<br>[5.5, 43.3] |
| EvolveRank (SaProt-1.3B) | 4 | 99.5<br>[98.6, 100.0] | 95.8<br>[91.2, 99.6] | 80.4<br>[66.7, 92.5] | 19.5<br>[5.7, 33.8] | 16.3<br>[4.0, 29.7] |
|  | 8 | 96.2<br>[92.5, 99.6] | 90.6<br>[82.4, 98.1] | 73.2<br>[60.0, 85.4] | 19.4<br>[5.8, 32.9] | 16.7<br>[5.0, 30.0] |
|  | 16 | 88.6<br>[79.6, 96.7] | 82.3<br>[71.4, 92.9] | 63.7<br>[50.2, 75.4] | 19.7<br>[6.0, 33.3] | 17.0<br>[5.3, 30.3] |
| EvolveRank (ESMC-6B) | 4 | 97.7<br>[94.3, 99.8] | 94.9<br>[90.7, 98.7] | 79.7<br>[65.2, 92.9] | 24.7<br>[8.9, 39.6] | 20.2<br>[5.0, 35.2] |
|  | 8 | 95.4<br>[91.7, 98.9] | 90.0<br>[81.9, 97.1] | 74.1<br>[56.6, 89.6] | 27.0<br>[9.6, 41.8] | 27.0<br>[5.0, 51.7] |
|  | 16 | 91.7<br>[84.8, 98.2] | 82.8<br>[69.6, 95.0] | 69.2<br>[50.4, 86.8] | 28.4<br>[10.6, 45.4] | 27.0<br>[5.0, 51.7] |
| *Individual methods with ESM-2 650M prior* |  |  |  |  |  |  |
| Kermut | 4 | 96.2<br>[91.5, 100.0] | 94.2<br>[89.2, 98.3] | 88.9<br>[83.0, 94.6] | 21.6<br>[8.3, 34.8] | 22.7<br>[6.7, 43.0] |
|  | 8 | 95.0<br>[88.3, 100.0] | 92.9<br>[85.2, 98.3] | 87.0<br>[78.9, 94.4] | 23.7<br>[9.2, 36.8] | 23.2<br>[6.7, 44.5] |
|  | 16 | 93.9<br>[85.0, 100.0] | 91.6<br>[81.3, 98.4] | 83.0<br>[72.1, 92.5] | 25.3<br>[9.8, 40.0] | 27.2<br>[8.3, 48.2] |
| EvolveRank (ESM-2 650M, warm start) | 4 | **100.0**<br>**[100.0, 100.0]** | **100.0**<br>**[100.0, 100.0]** | **99.6**<br>**[98.8, 100.0]** | **39.6**<br>**[10.4, 72.9]** | **48.3**<br>**[15.0, 83.3]** |
|  | 8 | **100.0**<br>**[100.0, 100.0]** | **100.0**<br>**[100.0, 100.0]** | **98.1**<br>**[94.4, 100.0]** | **41.7**<br>**[10.4, 75.1]** | **48.3**<br>**[15.0, 83.3]** |
|  | 16 | **99.9**<br>**[99.7, 100.0]** | **97.9**<br>**[95.8, 100.0]** | **92.6**<br>**[85.3, 99.0]** | 36.5<br>[8.3, 67.7] | **48.3**<br>**[15.0, 83.3]** |
| **Method** | ***k*** | **Precision@*k* ↑** |  |  | **Recall@*k* ↑** | **FoundTop1 ↑** |
|  |  | **top 10%** | **top 5%** | **top 1%** |  |  |
| *Ensembles (minimum-rank merge)* |  |  |  |  |  |  |
| Kermut + EvolveR-ank (ESM-2 15B) | 4 | 96.9<br>[92.8, 100.0] | 94.9<br>[90.0, 98.8] | 86.4<br>[75.5, 95.0] | 37.8<br>[16.2, 56.9] | 41.5<br>[16.5, 63.2] |
|  | 8 | 95.3<br>[91.3, 99.2] | 92.6<br>[87.8, 97.1] | 84.2<br>[75.0, 92.7] | 37.8<br>[16.4, 56.6] | 43.2<br>[16.7, 66.5] |
|  | 16 | 93.7<br>[87.8, 98.6] | 89.6<br>[82.8, 95.9] | 78.3<br>[69.2, 87.5] | **38.2**<br>**[15.3, 58.8]** | 45.2<br>[16.7, 70.2] |

#### E.4.7 Lattice: 480 measurements

The leading configuration changes with nomination size and metric. EvolveRank with ESM-2 650M has the highest mean top-10% and top-5% precision at *k* = 8, while EvolveRank with SaProt-650M leads on these metrics at *k* = 16, 32, 64, 96. For top-1% precision, EvolveRank with SaProt-650M leads at *k* = 8, 16, 32 and Kermut leads at *k* = 64, 96. For Recall@*k*, EvolveRank with ESMC-6B leads at *k* = 8, 16, 32 and Kermut without the zero-shot prior leads at *k* = 64, 96. FoundTop1 is highest for Kermut without the prior at *k* = 8, 16, 32, 96 and for Kermut with the prior at *k* = 64. These changes arise from rescoring the same final rankings, with no change to the acquisition trajectories. See table E.14.

**Table E.14:** Lattice benchmark at 480 measurements, averaged over protein families. Each method nominates *k* ∈ {8, 16, 32, 64, 96} variants from its final ranking. Results are averaged over 10 campaigns per landscape, then within each protein family, with equal weight assigned to the six families (DHFR, GB1, ParD2, ParD3, TEV and TrpB; the 10 TrpB landscapes are pooled). Values are percentages, with 95% bootstrap confidence intervals (1,000 resamples of the six families) given in brackets. Boldface marks the highest mean for each nomination size and metric among the configurations shown.

| **Method** | ***k*** | **Precision@*k* ↑** |  |  | **Recall@*k* ↑** | **FoundTop1 ↑** |
|  |  | **top 10%** | **top 5%** | **top 1%** |  |  |
|---|---|---|---|---|---|---|
| *Individual methods (shared random init)* |  |  |  |  |  |  |
| ALDE (boosting + greedy) | 8 | 92.2<br>[81.8, 100.0] | 90.7<br>[79.0, 100.0] | 86.2<br>[72.9, 98.1] | 38.2<br>[18.5, 56.5] | 43.5<br>[10.2, 73.5] |
|  | 16 | 90.9<br>[80.1, 100.0] | 88.8<br>[75.7, 100.0] | 83.5<br>[69.3, 96.7] | 38.9<br>[18.6, 57.1] | 53.5<br>[23.5, 80.0] |
|  | 32 | 90.0<br>[78.0, 100.0] | 87.8<br>[74.2, 99.9] | 79.6<br>[65.2, 93.6] | 41.8<br>[18.2, 62.4] | 57.0<br>[26.7, 83.3] |
|  | 64 | 88.7<br>[76.2, 100.0] | 86.2<br>[71.7, 99.9] | 70.4<br>[56.2, 84.5] | 43.1<br>[19.5, 64.0] | 57.2<br>[26.7, 83.3] |
|  | 96 | 87.8<br>[75.0, 99.9] | 85.0<br>[70.2, 99.7] | 58.8<br>[47.2, 72.0] | 44.0<br>[19.7, 65.5] | 57.3<br>[26.7, 83.3] |
| Kermut without zero-shot prior | 8 | 96.3<br>[91.1, 100.0] | 94.9<br>[88.1, 100.0] | 92.4<br>[82.5, 100.0] | 58.3<br>[28.5, 82.9] | **70.8<br>[37.5, 94.2]** |
|  | 16 | 95.5<br>[89.1, 100.0] | 94.2<br>[85.8, 100.0] | 91.3<br>[80.0, 100.0] | 55.4<br>[26.8, 79.0] | **71.5<br>[38.2, 94.8]** |
|  | 32 | 94.7<br>[86.8, 100.0] | 93.4<br>[83.6, 100.0] | 90.1<br>[76.8, 99.9] | 57.9<br>[28.2, 83.2] | **71.7<br>[38.3, 95.0]** |
|  | 64 | 93.7<br>[84.2, 100.0] | 92.2<br>[80.3, 100.0] | 87.2<br>[70.2, 99.1] | **58.2<br>[27.8, 83.4]** | 71.7<br>[38.3, 95.0] |
|  | 96 | 93.0<br>[82.1, 100.0] | 91.0<br>[77.3, 99.9] | 75.1<br>[58.8, 88.0] | **57.9<br>[27.1, 84.2]** | **73.7<br>[40.3, 95.3]** |
| EVOLVEpro (ESM-2 15B) | 8 | 98.2<br>[95.7, 100.0] | 98.1<br>[95.6, 100.0] | 96.3<br>[92.5, 100.0] | 51.7<br>[27.5, 69.2] | 53.7<br>[28.3, 73.3] |
|  | 16 | 96.7<br>[91.5, 100.0] | 96.5<br>[91.3, 100.0] | 93.5<br>[86.8, 100.0] | 50.0<br>[26.3, 68.8] | 62.0<br>[35.0, 81.7] |
|  | 32 | 95.6<br>[89.0, 100.0] | 94.8<br>[87.7, 100.0] | 90.0<br>[79.8, 99.8] | 53.8<br>[28.4, 72.4] | 62.2<br>[35.0, 81.7] |
|  | 64 | 93.7<br>[85.0, 99.9] | 92.1<br>[82.7, 99.9] | 81.0<br>[68.5, 92.8] | 54.6<br>[28.8, 74.1] | 62.2<br>[35.0, 81.7] |
|  | 96 | 92.4<br>[83.0, 99.8] | 90.1<br>[79.9, 99.8] | 67.9<br>[55.3, 81.6] | 53.4<br>[27.6, 74.2] | 64.0<br>[35.0, 85.7] |
| **Method** | ***k*** | **Precision@*k* ↑** |  |  | **Recall@*k* ↑** | **FoundTop1 ↑** |
|  |  | **top 10%** | **top 5%** | **top 1%** |  |  |
| EvolveRank (ESM-2 650M) | 8 | **98.9<br>[97.3, 100.0]** | **98.5<br>[96.0, 100.0]** | 96.2<br>[90.6, 99.8] | 53.6<br>[22.7, 80.1] | 50.7<br>[18.0, 80.0] |
|  | 16 | 98.6<br>[96.3, 99.9] | 98.3<br>[95.4, 99.9] | 93.7<br>[86.3, 99.5] | 52.8<br>[22.3, 79.0] | 52.3<br>[18.0, 81.7] |
|  | 32 | 98.7<br>[96.9, 99.8] | 97.9<br>[95.2, 99.8] | 90.4<br>[80.9, 99.3] | 53.2<br>[24.0, 78.5] | 52.5<br>[18.3, 81.7] |
|  | 64 | 97.9<br>[96.1, 99.6] | 95.1<br>[90.7, 99.3] | 84.3<br>[69.9, 95.1] | 52.6<br>[24.0, 77.5] | 52.5<br>[18.3, 81.7] |
|  | 96 | 96.0<br>[92.9, 99.1] | 91.9<br>[84.3, 98.6] | 68.6<br>[54.5, 80.4] | 51.3<br>[23.4, 75.9] | 52.8<br>[19.0, 81.7] |
| EvolveRank (SaProt-650M) | 8 | 98.5<br>[96.5, 100.0] | 98.3<br>[96.2, 100.0] | **97.9<br>[95.9, 99.6]** | 55.3<br>[27.3, 80.0] | 60.2<br>[30.0, 86.7] |
|  | 16 | **99.2<br>[98.2, 100.0]** | **99.1<br>[98.1, 99.9]** | **97.0<br>[93.4, 99.5]** | 55.1<br>[24.4, 81.4] | 60.5<br>[30.0, 86.7] |
|  | 32 | **99.3<br>[98.8, 99.8]** | **99.1<br>[98.5, 99.7]** | **94.5<br>[85.9, 99.4]** | 55.0<br>[25.8, 80.5] | 60.5<br>[30.0, 86.7] |
|  | 64 | **98.7<br>[97.5, 99.7]** | **97.1<br>[93.5, 99.5]** | 87.1<br>[73.6, 95.5] | 53.1<br>[24.5, 77.8] | 60.7<br>[30.0, 86.7] |
|  | 96 | **97.5<br>[94.4, 99.5]** | **94.9<br>[87.3, 99.3]** | 73.2<br>[57.4, 87.2] | 52.2<br>[24.2, 76.9] | 61.0<br>[30.0, 87.0] |
| EvolveRank (ESMC-6B) | 8 | 98.2<br>[94.9, 100.0] | 98.2<br>[94.9, 100.0] | 96.2<br>[91.2, 100.0] | **62.7<br>[32.7, 85.6]** | 58.3<br>[26.7, 86.7] |
|  | 16 | 98.1<br>[94.5, 100.0] | 98.0<br>[94.4, 99.9] | 91.9<br>[82.8, 99.7] | **59.0<br>[29.3, 83.9]** | 58.5<br>[26.7, 86.8] |
|  | 32 | 98.1<br>[95.2, 99.8] | 97.6<br>[94.5, 99.7] | 88.5<br>[77.6, 99.3] | **58.7<br>[29.3, 82.5]** | 58.5<br>[26.7, 86.8] |
|  | 64 | 97.1<br>[93.9, 99.5] | 94.1<br>[88.6, 99.3] | 83.4<br>[67.8, 96.5] | 57.1<br>[28.5, 81.0] | 58.5<br>[26.7, 86.8] |
|  | 96 | 95.0<br>[90.8, 99.1] | 90.8<br>[81.6, 98.6] | 69.1<br>[54.4, 80.6] | 55.1<br>[26.6, 79.0] | 58.5<br>[26.7, 86.8] |
| *Individual methods with ESM-2 650M prior* |  |  |  |  |  |  |
| Kermut | 8 | 98.1<br>[94.2, 100.0] | 97.4<br>[92.3, 100.0] | 95.8<br>[87.9, 100.0] | 57.7<br>[26.9, 84.6] | 69.2<br>[37.5, 93.4] |
|  | 16 | 97.3<br>[91.8, 100.0] | 96.5<br>[89.5, 100.0] | 94.2<br>[84.6, 100.0] | 55.0<br>[26.2, 79.8] | 69.8<br>[38.2, 93.4] |
|  | 32 | 96.3<br>[89.2, 100.0] | 95.5<br>[86.7, 100.0] | 92.5<br>[80.7, 99.8] | 57.2<br>[27.9, 83.4] | 70.2<br>[38.3, 93.7] |
|  | 64 | 95.2<br>[86.2, 99.9] | 94.0<br>[82.9, 99.8] | **89.4<br>[73.7, 98.8]** | 58.0<br>[27.7, 84.2] | **72.0<br>[40.0, 94.0]** |
|  | 96 | 94.3<br>[83.9, 99.8] | 92.8<br>[80.0, 99.8] | **77.0<br>[60.0, 89.3]** | 57.6<br>[27.0, 84.6] | 72.0<br>[40.0, 94.0] |

table E.15 summarizes the highest-mean configuration across *k* ∈ {4, 8, 16} for all three tasks and indicates whether the complete method ordering remains unchanged across *k*. Even when the leading method is stable, the full ordering can shift: for example, on Ladder A at 80 measurements, EVOLVEpro has higher mean top-10% precision than adaptive Kermut at *k* = 8 (95.4% versus 92.5%), while Kermut has the higher mean at *k* = 16 (86.5% versus 85.6%); on Lattice at 480 measurements, EvolveRank with SaProt-650M has higher mean top-1% precision than Kermut at *k* = 16 (97.0% versus 94.2%), while Kermut has the higher mean at *k* = 96 (77.0% versus 73.2%).

**Table E.15.** Method rankings across final nomination sizes. Entries identify the highest-mean configuration among those evaluated (six on Ladder A, seven on Ladder B and eleven on Lattice) for each *k*. “Full order stable?” indicates whether the complete ordering of mean scores, including ties, is unchanged across *k* = 4, 8, 16. Warm start uses ESM-2 650M zero-shot top-16 predictions as the initial measurements. All comparisons are descriptive.

| **Metric** | *k* = 4 | *k* = 8 | *k* = 16 | **Full order<br>stable?** |
|---|---|---|---|---|
| **Ladder A: 80 measurements** |  |  |  |  |
| Precision: top 10% | EvolveRank<br>(SaProt-1.3B) | EvolveRank<br>(SaProt-1.3B) | EvolveRank<br>(SaProt-1.3B) | No |
| Precision: top 5% | EvolveRank<br>(SaProt-1.3B) | EvolveRank<br>(SaProt-1.3B) | EvolveRank<br>(SaProt-1.3B) | No |
| Precision: top 1% | EvolveRank<br>(SaProt-1.3B) | EvolveRank<br>(SaProt-1.3B) | EvolveRank<br>(SaProt-1.3B) | Yes |
| Recall@*k* | EvolveRank<br>(SaProt-1.3B) | EvolveRank<br>(SaProt-1.3B) | EvolveRank<br>(SaProt-1.3B) | Yes |
| FoundTop1 | EvolveRank<br>(SaProt-1.3B) | EvolveRank<br>(SaProt-1.3B) | EvolveRank<br>(SaProt-1.3B) | Yes |
| UniqPos | EvolveRank<br>(SaProt-1.3B) | EvolveRank<br>(SaProt-1.3B) | EvolveRank<br>(SaProt-1.3B) | No |
| **Ladder B: fixed training splits** |  |  |  |  |
| Precision: top 10% | Kermut + EvolveRank<br>(ESM-2 15B) | Kermut + EvolveRank<br>(ESM-2 15B) | Kermut + EvolveRank<br>(ESM-2 15B) | No |
| Precision: top 5% | Kermut | Kermut + EvolveRank<br>(ESM-2 15B) | Kermut + EvolveRank<br>(ESM-2 15B) | No |
| Precision: top 1% | Kermut + EvolveRank<br>(ESM-2 15B) | Kermut + EvolveRank<br>(ESM-2 15B) | Kermut + EvolveRank<br>(ESM-2 15B) | No |
| Recall@*k* | Kermut | Kermut + EvolveRank<br>(ESM-2 15B) | Kermut + EvolveRank<br>(ESM-2 15B) | No |
| FoundTop1 | Kermut + EvolveRank<br>(ESM-2 15B) | Kermut + EvolveRank<br>(ESM-2 15B) | Kermut + EvolveRank<br>(ESM-2 15B) | No |
| **Lattice: 80 measurements** |  |  |  |  |
| Precision: top 10% | EvolveRank<br>(ESM-2 650M,<br>warm start) | EvolveRank<br>(ESM-2 650M,<br>warm start) | EvolveRank<br>(ESM-2 650M,<br>warm start) | No |
| Precision: top 5% | EvolveRank<br>(ESM-2 650M,<br>warm start) | EvolveRank<br>(ESM-2 650M,<br>warm start) | EvolveRank<br>(ESM-2 650M,<br>warm start) | No |
| Precision: top 1% | EvolveRank<br>(ESM-2 650M,<br>warm start) | EvolveRank<br>(ESM-2 650M,<br>warm start) | EvolveRank<br>(ESM-2 650M,<br>warm start) | No |
| Recall@*k* | EvolveRank<br>(ESM-2 650M,<br>warm start) | EvolveRank<br>(ESM-2 650M,<br>warm start) | Kermut + EvolveRank<br>(ESM-2 15B) | No |
| FoundTop1 | EvolveRank<br>(ESM-2 650M,<br>warm start) | EvolveRank<br>(ESM-2 650M,<br>warm start) | EvolveRank<br>(ESM-2 650M,<br>warm start) | No |

